# Dynamics-informed differentiable learning from multiscale data for adaptive combination therapy in cancer

**DOI:** 10.64898/2026.12.28.777110

**Authors:** Tengfei Wang, Han Ma, Zishu Pan, Xiufen Zou

## Abstract

Adaptive combination immunotherapy is limited by the mismatch between destructive single-cell immune snapshots and population-level tumor-burden measurements. We develop MultiNeD–DiFCoN, a multiscale computational framework to learn tumor–immune dynamics from multiscale data and translate them into adaptive dosing strategies. MultiNeD (Multiscale Neural–mechanistic Dynamics) integrates neural optimal transport with mechanistic modeling to infer treatment-conditioned tumor–immune dynamics from unpaired single-cell RNA-sequencing snapshots and longitudinal tumor-volume measurements, thereby predicting held-out cellular-state distributions and tumor trajectories. Model-based perturbation analysis yielded a sensitivity-weighted CD8^+^ T cell score (SW-CD8) associated with survival outcomes in independent human melanoma cohorts. DiFCoN (Differentiable Feedback–Control Network) then learns history-aware feedback dosing through a differentiable simulator. Across 32 virtual patients, it produced individualized schedules that reduced final tumor burden and total drug use versus fixed treatment, while revealing efficacy–dose trade-offs without patient-specific mechanistic parameters. This framework offers a generalizable computational strategy for learning multiscale dynamics and guiding adaptive interventions.

## 1 Introduction

Combination immunotherapy is a sequential decision problem in which the effects of each treatment depend on the evolving tumor burden, immune-cell functional states and prior drug exposure (Zemek et al., 2024). However, these processes are observed through fundamentally different data streams. Single-cell RNA sequencing captures destructive snapshots of different cells at discrete time points, whereas tumor burden is measured through population-level trajectories (Weinreb et al., 2018). A central challenge is therefore to reconstruct treatment-conditioned tumor–immune dynamics from sparse, unpaired observations across biological scales and leverage the learned dynamics to guide subsequent treatment strategies (Clarke and Fisher, 2020; Butner et al., 2022; Li et al., 2026; Shalita and Amit, 2026).

CD8^+^ T cells are central to antitumor immunity, but their contributions to tumor control depend not only on their abundance but also on their dynamic functional states and differentiation programs (van der Leun et al., 2020; Gebhardt et al., 2023; Miller et al., 2019). These programs, encompassing those associated with precursor states, activation, effector function, cytotoxicity and dysfunction, undergo treatment-dependent changes that shape T-cell-mediated tumor killing and therapeutic responses. Longitudinal single-cell studies have revealed dynamic changes in CD8^+^ T cell states and population composition during treatment (Liu et al., 2022a). Notably, PD-1 blockade altered the differentiation and recruitment of tumor-specific CD8^+^ T cells; combining PD-1 blockade with 4-1BB stimulation enhanced the proliferation and recruitment of activated precursor cells and improved tumor control (Barboy et al., 2024). In melanoma patients, combined PD-1 and CTLA-4 blockade elicited stronger late CD8^+^ T cell clonal responses than either monotherapy (Wang et al., 2024). These findings underscore the importance of resolving treatment-dependent CD8^+^ T cell dynamics and linking them to tumor responses.

Inferring treatment-induced immune-cell dynamics from longitudinal single-cell data remains challenging because destructive sampling captures different cells at successive time points, leaving individual state transitions unobserved (Yeo et al., 2021; Qiu et al., 2022). Optimal transport (OT) provides a mathematical framework for connecting unpaired cell-state distributions (Schiebinger et al., 2019; Lavenant et al., 2024; Peyré and Cuturi, 2019), enabling the inference of perturbation responses and temporal relationships, as demonstrated by CellOT and moscot (Bunne et al., 2023; Klein et al., 2025). Continuous-time approaches, including Pseudodynamics, MIOFlow and TIGON, model cellular-state evolution between observed time points, with Pseudodynamics and TIGON also accounting for population-size changes (Fischer et al., 2019; Huguet et al., 2022; Sha et al., 2024). Neural differential-equation frameworks, such as scDiffEq and DynNet, model stochastic cellular dynamics, with DynNet additionally incorporating biophysical gene-regulatory structure (Vinyard et al., 2025; Dou et al., 2026). However, linking these inferred cellular dynamics to macroscopic tumor responses remains challenging.

Tumor burden and CD8^+^ T cell functional states are dynamically coupled across population and cellular scales: tumor growth influences T-cell stimulation and expansion, whereas T-cell abundance and functional programs jointly determine tumor-killing capacity (Mellman et al., 2023). Mechanistic tumor models have been used to guide treatment design (McDonald et al., 2023; Michor and Beal, 2015), including schedule optimization through optimal control (Liu et al., 2022b; Widdershins et al., 2026; Mahmoodifar et al., 2025; Ledzewicz et al., 2024; Maltas et al., 2024; Zhang et al., 2026a) and model-informed deep reinforcement learning (Gallagher et al., 2024; Liu et al., 2025; Yao et al., 2024; Aif et al., 2026; Chen et al., 2026). Mechanistic model-derived biomarkers have also been combined with clinical data in a deep learning model to predict individual survival following immune checkpoint inhibitor therapy (Butner et al., 2024). However, these tumor-oriented approaches generally do not resolve treatment-conditioned distributions of CD8^+^ T cell functional states. Conversely, single-cell transport models typically lack an explicit coupling to tumor growth dynamics. A key challenge therefore remains to connect treatment-conditioned cellular-state dynamics with population-level tumor responses and translate the resulting multiscale model into optimizing treatment strategies.

To address this gap, we propose MultiNeD–DiFCoN, a multiscale computational framework integrating Multiscale Neural–mechanistic Dynamics (MultiNeD) with the Differentiable Feedback–Control Network (DiFCoN). Using longitudinal single-cell data and tumor-volume measurements from mice treated with anti-PD-1 and anti-4-1BB (Barboy et al., 2024), MultiNeD learns treatment-conditioned CD8^+^ T cell dynamics in a five-dimensional functional space defined by program scores and couples these dynamics to a mechanistic tumor–immune model. We evaluate its predictive performance at held-out time points and use model-derived program sensitivities to construct an immune score for assessment in independent human cohorts. Using the calibrated model, we train DiFCoN as a history-aware strategy network for individualized dose allocation and timing. Finally, we evaluate the learned dosing strategies in heterogeneous virtual patients, comparing tumor control, drug use and computational efficiency with fixed treatment schedules and alternative optimization methods. By bridging multiscale biological data, mechanistic dynamical modeling and differentiable feedback control, this framework provides a computational foundation for translating heterogeneous biological observations into mechanistically informed individualized treatment strategies.

## 2 Results

### 2.1 Overview of the MultiNeD–DiFCoN framework

Figure 1 provides an overview of MultiNeD–DiFCoN, a two-stage framework connecting multiscale dynamics learning with differentiable feedback control. The framework integrates longitudinal population-level measurements, treatment actions and unpaired single-cell snapshots (Fig. 1A). In this study, we use tumor-volume measurements, treatment schedules and single-cell RNA sequencing (scRNA-seq) data from CD8^+^ T cells in control, anti-PD-1, anti-4-1BB and combination-treatment groups (Barboy et al., 2024), with cellular states represented by five functional program scores.

**Figure 1:**
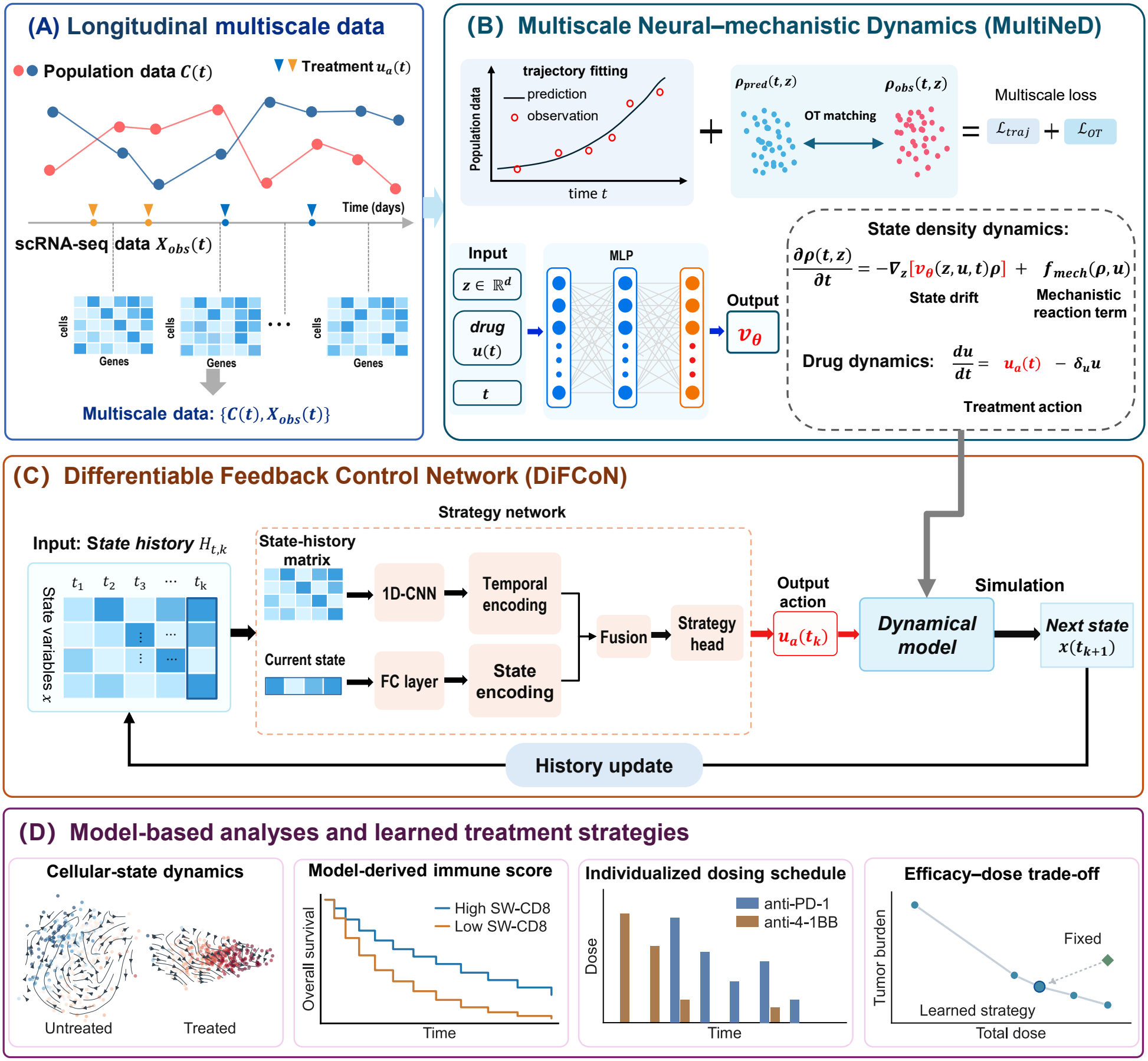
MultiNeD–DiFCoN integrates multiscale dynamics learning with differentiable feedback control. **A**, Longitudinal population-level observations *C*(*t*), treatment actions *u*_*a*_(*t*) and scRNA-seq snapshots *X*_obs_ (*t*) collected from different cells across time points provide multiscale inputs. **B**, Multiscale Neural–mechanistic Dynamics (MultiNeD) combines a neural drift field conditioned on cellular state, drug exposure and time with mechanistic population dynamics. Treatment actions determine time-varying drug exposure, while population-trajectory fitting and optimal-transport matching of predicted and observed cell-state distributions jointly constrain the model. The displayed density equation schematically represents neural transport and mechanistic effects, with *f*_mech_ denoting the mechanistic contribution. **C**, The Differentiable Feedback–Control Network (DiFCoN) combines temporal convolutional encoding of state history with fully connected encoding of the current state to generate treatment actions. The strategy network is trained by differentiating treatment objectives through the calibrated dynamical model, whose parameters remain fixed. Predicted next states update the observation history for subsequent decisions, forming a feedback loop. **D**, Illustrative downstream analyses and outputs: cellular-state dynamics, associations between the model-based sensitivity-weighted CD8^+^ T cell score (SW-CD8) and clinical outcomes, individualized dosing schedules and efficacy–dose trade-offs of the learned strategies.

In the first stage, MultiNeD couples neural modeling of cellular-state evolution with mechanistic population-level dynamics (Fig. 1B). A neural drift field conditioned on cellular state, drug exposure and time describes the continuous evolution of cell-state distributions, while mechanistic equations capture population-level dynamics and their interactions with cellular states. Joint calibration combines optimal-transport matching of predicted and observed cell-state distributions with population-trajectory fitting to constrain the coupled model. In this study, the framework links CD8^+^ T cell functional-state dynamics with tumor growth and effective CD8^+^ T cell abundance, allowing cellular functional activity to influence model-predicted tumor killing.

In the second stage, DiFCoN uses the calibrated dynamics model as a fixed differentiable simulator to train a history-aware strategy network (Fig. 1C). The network combines current and historical state information to generate treatment actions, while simulated responses update its inputs for subsequent decisions. We train the strategy network across heterogeneous virtual patients to optimize anti-PD-1 and anti-4-1BB dose allocation and timing under daily and cumulative dose constraints.

Together, these components support complementary downstream analyses and applications (Fig. 1D). MultiNeD is used to characterize treatment-dependent cellular-state dynamics and derive a model-based sensitivity-weighted CD8^+^ T cell score (SW-CD8) for assessing associations with clinical outcomes in independent human cohorts. The trained strategy network generates individualized dosing schedules, which are evaluated in terms of tumor control and drug use to examine efficacy–dose trade-offs.

### 2.2 An interpretable multiscale model connects CD8^+^ T cell functional states to tumor growth

To investigate how CD8^+^ T cell functional-state dynamics relate to tumor response, we analyzed longitudinal single-cell transcriptomic data comprising 52,731 tumor-associated CD8^+^ T cells across 21 treatment–time distributions from control, anti-PD-1, anti-4-1BB and combination treatment groups (Barboy et al., 2024). Each cell was represented by five functional program scores for precursor, activation, early effector, cytotoxic and dysfunction, forming a five-dimensional state vector **z** ∈ ℝ^5^ (see Methods). We formulated a multiscale model coupling tumor growth dynamics, the evolution of CD8^+^ T cell state distributions, and drug exposure dynamics (equation (1)). Within this model, a treatment-conditioned neural drift field describes cellular-state evolution (equation (2)), while CD8^+^ T cell functional activity is calculated from program scores (equation (3)). Together, these components capture the bidirectional interactions between CD8^+^ T cell dynamics and tumor growth.

### 2.3 Optimal-transport-constrained neural dynamics reproduce cellular and tumor trajectories

We calibrated the neural drift network and mechanistic parameters using a multiscale joint loss that combines optimal-transport matching of cellular-state distributions with tumor-volume fitting (see Methods). The calibrated model reproduced the observed mean tumor-volume trajectories across the four treatment groups, with *R*^2^ values of 0.931, 0.941, 0.903 and 0.946 for control, anti-PD-1, anti-4-1BB and combination treatment, respectively (Fig. 2a). The model also revealed distinct treatment-dependent patterns in the inferred effective CD8^+^ T cell abundance and total CD8^+^ T cell activity, with elevated values under anti-4-1BB and combination treatment (Fig. 2b). At the cellular level, fitted mean program scores closely matched the observed values (linear-fit *R*^2^ = 0.922, mean absolute error (MAE) = 0.025; Fig. 2d). Simulations under the four experimental treatment schedules further characterized the temporal evolution of program-score distributions (Supplementary Fig. S3).

**Figure 2:**
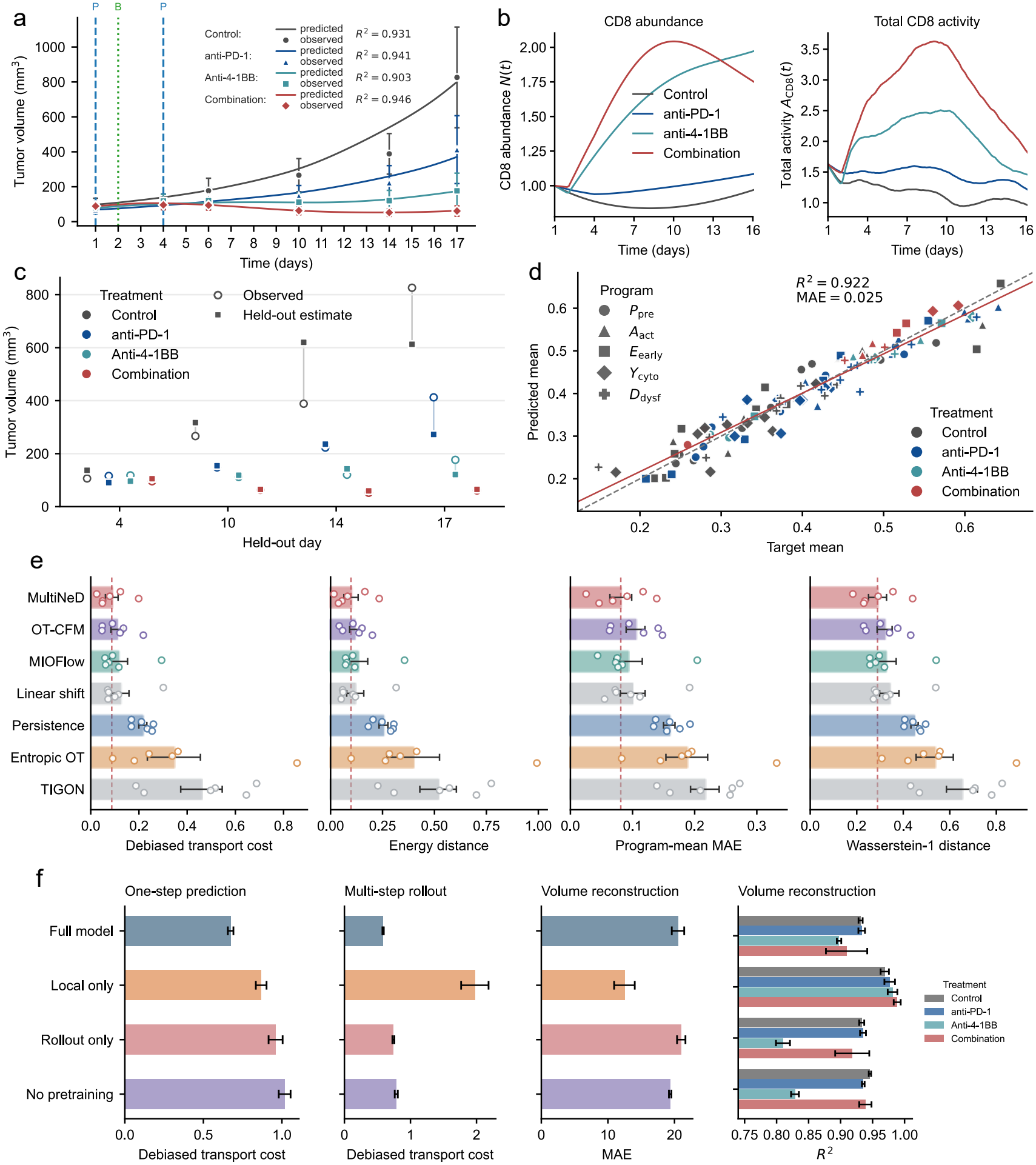
Evaluation of the coupled dynamics. **a**, Observed tumor-volumes (symbols; mean ± s.e.m.) and fitted trajectories (lines) across four treatment groups. Vertical dashed lines indicate anti-PD-1 (P) and anti-4-1BB (B) dosing. **b**, Model-inferred effective CD8^+^ T cell abundance *N*(*t*) and total CD8^+^ T cell activity *A*_CD8_ (*t*) = *a*(*t*)*N*(*t*). **c**, Observed tumor-volumes (open circles) and model estimates from leave-one-time-point-out evaluation (squares, mean ± s.d.) on days 4, 10, 14 and 17. **d**, Predicted versus observed mean program scores on robust [0, 1] coordinates. Colors indicate treatments and symbols indicate programs; dashed and solid lines represent identity and linear regression, respectively. **e**, Leave-one-time-point-out evaluation of seven methods across six cellular treatment–time distributions, using debiased transport cost, energy distance, program-mean MAE and Wasserstein-1 distance. Points show fold-level results. Bars show the across-fold mean ± s.e.m. MultiNeD denotes its neural drift module in this benchmark. Red dashed lines indicate MultiNeD means. **f**, Full-data training ablations showing one-step transport cost, multi-step rollout cost, tumor-volume MAE and treatment-specific reconstruction *R*^2^. Bars indicate mean ± s.d.

We next evaluated tumor-volume estimates by withholding measurements at individual time points in each treatment group (Fig. 2c). Measurements on days 4, 10, 14 and 17 were excluded in turn, together with the corresponding single-cell distributions when available (see Methods). The model estimates closely matched observed tumor-volumes under combination treatment, whereas larger deviations occurred in the control group, particularly at later time points. The mean absolute errors were 131.7, 46.1, 26.7 and 5.7 mm^3^ for control, anti-PD-1, anti-4-1BB and combination treatment, respectively (Supplementary Fig. S1b).

To evaluate held-out cellular states, we compared the neural drift model trained on single-cell data with six alternative methods across six held-out treatment–time distributions (Fig. 2e). These included OT-CFM (Tong et al., 2024), MIOFlow (Huguet et al., 2022) and TIGON (Sha et al., 2024), which were adapted to include treatment indicators. The neural drift module achieved the lowest mean errors across all four metrics (Supplementary Fig. S1a; Supplementary Table S1). We then coupled the neural drift with mechanistic CD8^+^ T cell abundance and tumor-growth dynamics, jointly calibrating the full MultiNeD model using single-cell distributions and tumor-volume measurements. In the full-data evaluation, joint calibration reduced treatment-averaged transport cost, energy distance and Wasserstein-1 distance, and increased program-mean MAE (Supplementary Table S1).

Training-objective ablations revealed differences in cellular-state reconstruction and tumor-volume fitting (Fig. 2f). Compared with local-only training, the full model achieved lower transport costs for both one-step reconstruction and multi-step rollout, with the latter decreasing from 1.975 to 0.586. In contrast, local-only training yielded a lower tumor-volume fitting MAE (12.48 versus 20.53 mm^3^). These findings highlight the importance of constraining cellular-state dynamics beyond fitting tumor-volume trajectories alone. Additional training analyses and loss-function variants are presented in Supplementary Fig. S1c,d and Supplementary Table S2.

To characterize treatment-specific CD8^+^ T cell dynamics, we projected simulated cellular states from days 1–6 onto a common diffusion-map embedding (Fig. 3a). Compared with the broadly dispersed states under control, anti-4-1BB and combination treatment showed more concentrated distributions, with combination treatment preferentially occupying regions of higher cytotoxic program scores (Fig. 3a,b). The projected functional-state velocity field further revealed distinct directional patterns across treatments. Control showed more heterogeneous flow directions over a broader state space, whereas combination treatment exhibited more coherent local velocity patterns within a narrower, cytotoxic-enriched region (Fig. 3b). Additional program-specific projections showed higher activation and early effector scores and lower precursor scores in regions enriched under combination treatment (Supplementary Fig. S2a–d). Together, these results show that MultiNeD not only reconstructs treatment-dependent cellular-state distributions but also infers the directions of continuous-time functional-state evolution, enabling further analysis of how immunotherapy reshapes CD8^+^ T cell dynamics.

**Figure 3:**
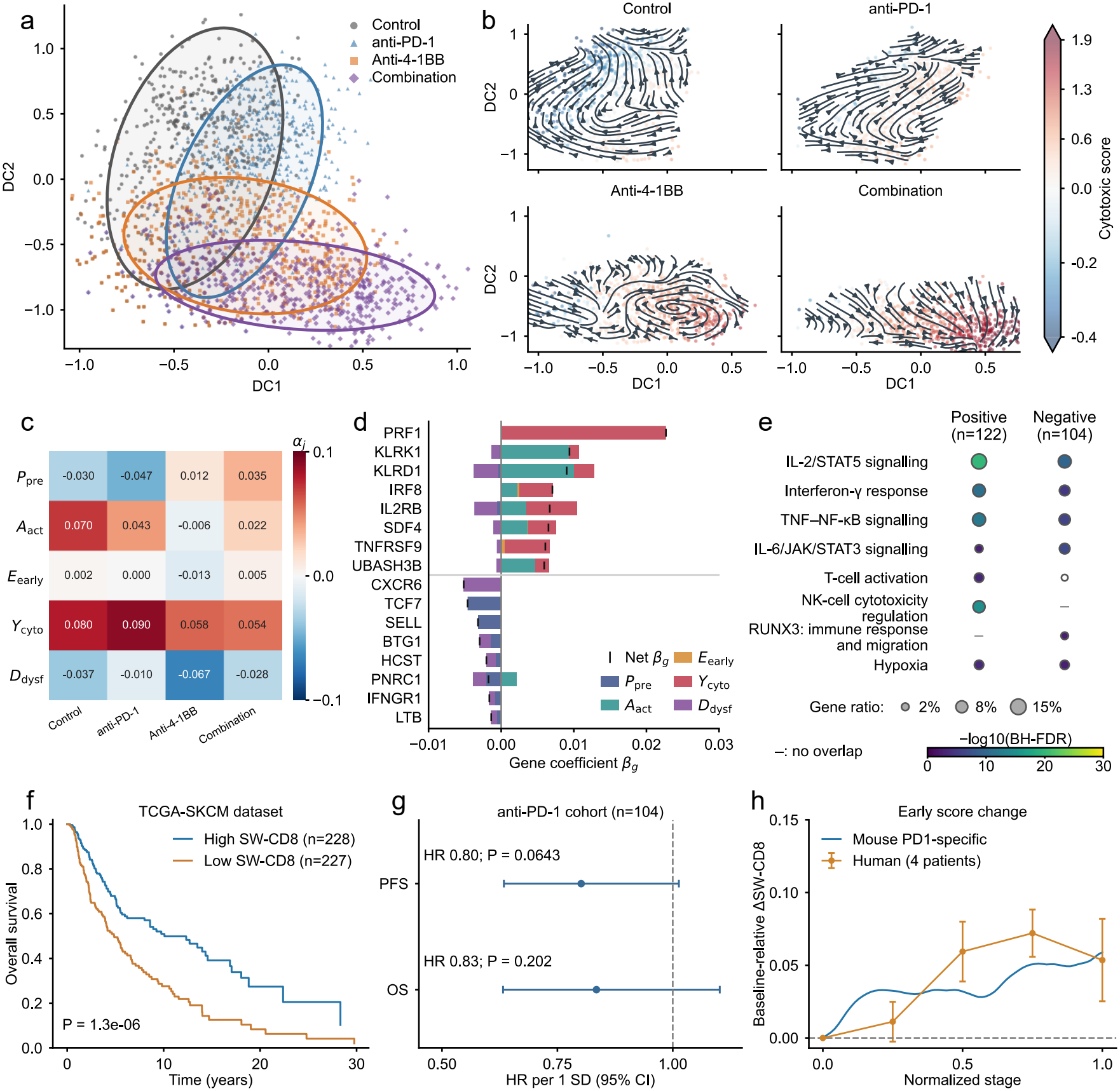
Treatment-conditioned cellular dynamics, SW-CD8 composition and human outcome associations. **a**, Simulated CD8^+^ T cell pseudocells (weighted particle-group centroids) from days 1–6 projected onto a common diffusion map. Ellipses summarize treatment-specific state distributions. **b**, Streamlines show the projection of the learned neural drift evaluated along simulated trajectories under four treatments. Background colors show cytotoxic program scores. **c**, Treatment-specific program sensitivity weights from perturbations of ±0.5 program standard deviations, averaged across intervention days and simulations. Positive weights indicate reduced model-predicted cumulative tumor burden (CTB) with increasing program scores. **d**, Signed program contributions to the eight largest positive and eight most negative gene coefficients of control-weighted SW-CD8. Black marks indicate the net coefficients *β*_*g*_. **e**, Functional enrichment of genes with positive (*n* = 122) and negative (*n* = 104) SW-CD8 coefficients. Bubble size indicates gene ratio, and color represents −log_10_ of the Benjamini–Hochberg-adjusted *P* value; dashes indicate no overlap. **f**, TCGA-SKCM overall survival stratified by the median control-weighted SW-CD8 (high, *n* = 228; low, *n* = 227); two-sided log-rank test. **g**, Associations of anti-PD-1-weighted SW-CD8 with progression-free survival (PFS) and overall survival (OS) in 104 pretreatment melanoma samples (Liu et al., 2019). Points and intervals indicate hazard ratios per score standard deviation and 95% confidence intervals; *P* values are nominal Wald tests. **h**, Baseline-relative SW-CD8 changes in four human anti-PD-1 patients (mean ± s.e.m.) and mean control-adjusted changes in mouse anti-PD-1 simulations. Time axes are normalized independently for qualitative comparison.

### 2.4 Model-derived program sensitivities connect CD8^+^ T cell function to human melanoma outcomes

To assess the sensitivity of model-predicted tumor burden to individual CD8^+^ T cell functional programs, we perturbed each program score within the calibrated model and evaluated changes in cumulative tumor burden. These perturbations yielded treatment-specific sensitivity weights (Fig. 3c). Cytotoxic and Dysfunction showed consistently positive and negative mean weights, respectively, whereas Precursor and Activation exhibited greater treatment dependence. These opposing Cytotoxic and Dysfunction sensitivities were maintained across perturbation magnitudes, while some smaller weights changed sign (Supplementary Fig. S4a,b). We combined these weights with the functional program scores to construct a model-based sensitivity-weighted CD8^+^ T cell score (SW-CD8), keeping the mouse-derived weights fixed for subsequent human analyses.

To examine the gene-level composition of SW-CD8, we used program sensitivity weights derived under the control condition to obtain coefficients for 226 variable human genes. These included 122 positive and 104 negative coefficients (Fig. 3d,e), with PRF1 and CXCR6 showing the largest positive and negative coefficients, respectively. For genes shared across multiple programs, the net coefficients reflected their combined contributions. For example, the positive Activation and Cytotoxic contributions to KLRD1 outweighed its negative Precursor and Dysfunction contributions (Fig. 3d). Functional enrichment of genes with positive and negative coefficients highlighted cytokine responses, T-cell activation, cytotoxicity regulation, migration and hypoxia-related processes (Fig. 3e; Supplementary Fig. S5a,b).

We next evaluated associations between SW-CD8 and clinical outcomes in human melanoma cohorts using fixed program sensitivity weights derived from the mouse model. In TCGA-SKCM (Akbani et al., 2015; Goldman et al., 2020), SW-CD8 calculated using weights derived under the control condition stratified 455 patients into groups with different overall survival, with median survival of 3,683 days in the high-score group and 1,780 days in the low-score group (log-rank *P* = 1.35 × 10^−6^; Fig. 3f). A similar association was observed in the metastatic subset of 359 patients (Supplementary Fig. S4c). In an independent anti-PD-1 melanoma cohort of 104 pretreatment tumors (Liu et al., 2019), we evaluated the anti-PD-1-weighted SW-CD8. The HR per score SD was 0.802 for PFS (95% CI 0.634–1.013, *P* = 0.0643) and 0.835 for OS (95% CI 0.632–1.102, *P* = 0.202; Fig. 3g).

We further compared the survival discrimination of SW-CD8 with Ridge Cox models trained on human survival data. In TCGA-SKCM, the fixed SW-CD8 achieved C-indices of 0.626 and 0.615 in the full cohort and metastatic subset, respectively, numerically close to five-program Ridge Cox models (0.623 and 0.616), although lower than the all-mapped-gene Ridge Cox model (0.641 and 0.636; Supplementary Table S3). A reduced score retaining the 50 genes with the largest absolute coefficients closely reproduced the full SW-CD8 (Pearson *r* = 0.997 in both the full cohort and metastatic subset; Supplementary Table S3). These findings suggest that mouse-derived program weights can capture survival-associated information in human tumors without refitting, while allowing a more compact gene-level representation.

Finally, we examined longitudinal changes in SW-CD8 in non-naive CD8^+^ T cells from four patients receiving anti-PD-1 (Wang et al., 2024). Mean SW-CD8 increased relative to baseline at later visits, reaching its largest change at the third follow-up (0.072 ± 0.016, mean ± s.e.m.). Control-adjusted mouse anti-PD-1 simulations also showed an early increase (Fig. 3h; Supplementary Fig. S4d). These findings suggest that SW-CD8 may also reflect treatment-associated temporal changes in CD8^+^ T cell functional states.

### 2.5 A differentiable feedback network learns individualized dosing strategies

Building on the calibrated MultiNeD model, DiFCoN combines a fixed differentiable simulator with a history-aware strategy network to optimize individualized immunotherapy dosing. The network uses current tumor–immune states and recent treatment history to determine daily doses and their allocation between anti-PD-1 and anti-4-1BB, subject to daily and cumulative dose constraints. The training objective balances tumor suppression, preservation of CD8^+^ T cell functional activity and drug use (equation (15)).

In the test cohort of 32 virtual patients, the learned strategy achieved a mean final relative tumor burden of 0.495, compared with 0.623 under fixed combination treatment, 1.405 under anti-PD-1 and 1.107 under anti-4-1BB (Fig. 4a). The strategy also reduced cumulative tumor burden (Fig. 4b) and used a lower mean total dose than fixed combination treatment (2.354 versus 3.000 normalized units, Fig. 4d). Mean CD8^+^ T cell activity over the treatment course was 1.654 with DiFCoN and 1.594 with fixed combination treatment (nominal *P* = 0.0559, Fig. 4c). Final cytotoxic scores were comparable to those under fixed combination treatment, whereas dysfunction scores were lower (Supplementary Fig. S6c). Dosing schedules generally concentrated anti-4-1BB treatment early, with patient-specific variations in anti-PD-1 dosing and drug allocation (Fig. 4e,f).

**Figure 4:**
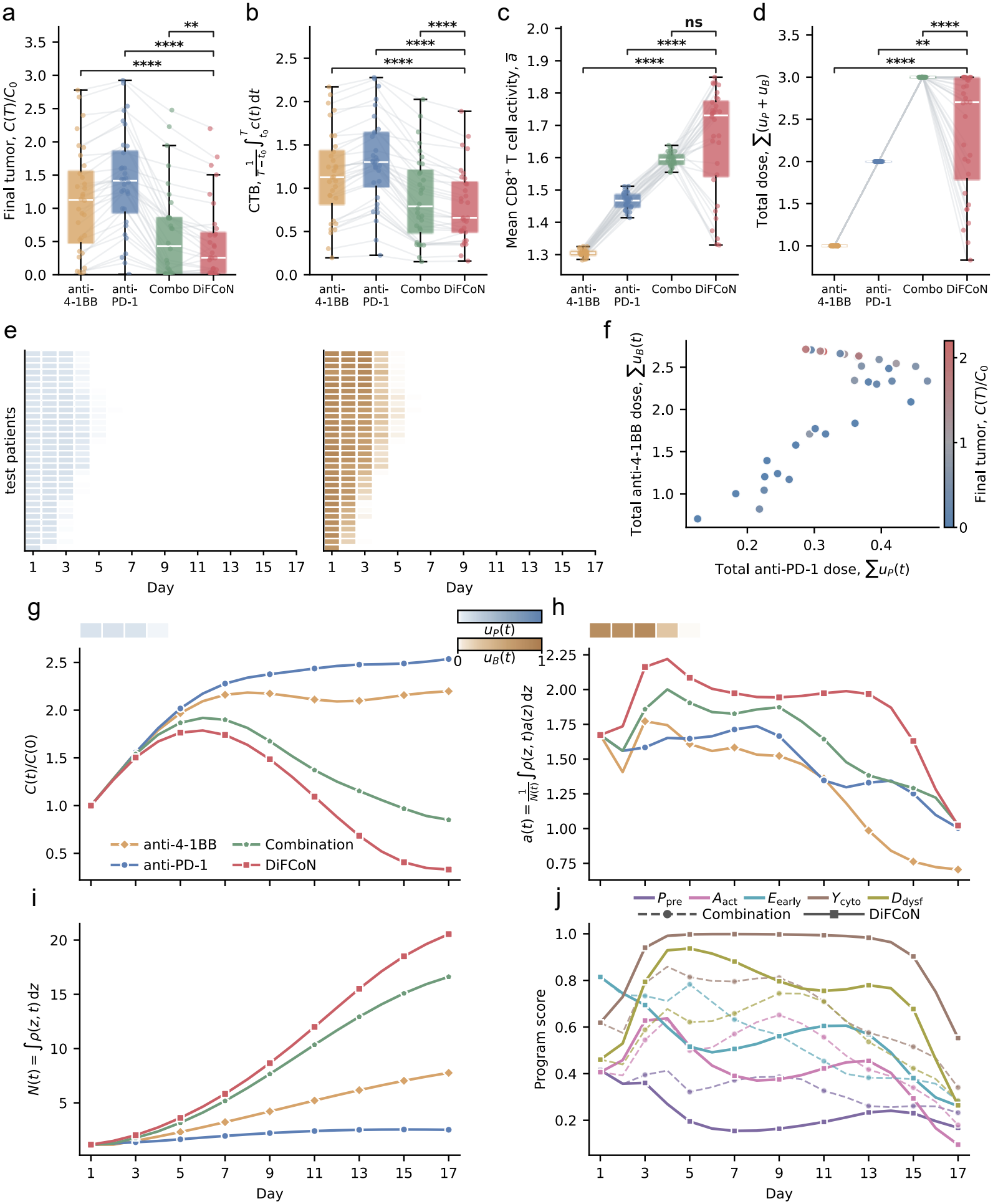
Individualized dosing and tumor–immune responses in virtual patients. a–d, Final relative tumor burden, cumulative tumor burden (CTB), mean CD8^+^ T cell activity over the treatment course and total dose across 32 test virtual patients. Boxes show medians and interquartile ranges, whiskers extend to data within 1.5 times the interquartile range, and lines connect paired patient outcomes. Asterisks indicate nominal two-sided paired *t* tests against the learned strategy: one to four asterisks denote *P* < 0.05, 0.01, 0.001 and 0.0001, respectively; ns, not significant. **e**, Patient-specific daily doses of anti-PD-1 (left) and anti-4-1BB (right). **f**, Per-patient total drug allocation, colored by final relative tumor burden. **g–j**, Tumor burden, mean CD8^+^ T cell activity, effective CD8^+^ T cell abundance and functional program scores for a selected virtual patient. Dose strips indicate the optimized schedule; program scores in **j** are sigmoid-transformed mean model coordinates.

We further examined the tumor–immune dynamics of a virtual patient selected for the largest improvement in the optimization objective relative to fixed combination treatment (Fig. 4g–j). The learned dosing strategy achieved greater tumor suppression, accompanied by higher late CD8^+^ T cell activity and effective abundance, together with changes in functional program scores. Training and validation losses decreased and stabilized (Supplementary Fig. S6a,b), and treatment outcomes were consistent across training runs (Supplementary Fig. S6d).

### 2.6 Dose penalties reveal efficacy–dose trade-offs and feedback dosing improves tumor control

Varying the normalized dose-penalty weight 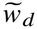 revealed an efficacy–dose trade-off (Fig. 5a). At weights of 0.1, 1.0 and 1.5, mean total doses decreased from 3.000 to 2.428 and 2.082 units, while mean final relative tumor burdens increased from 0.442 to 0.485 and 0.566, respectively. Objective ablations showed that removing the terminal tumor-burden penalty substantially increased final tumor burden, while removing the functional-preservation term impaired the maintenance of late CD8^+^ T cell activity. Removing the cumulative-burden term increased cumulative tumor burden. Total dose was similar with and without the efficiency term (2.569 and 2.562 normalized units, respectively, Fig. 5b and Supplementary Table S4).

**Figure 5:**
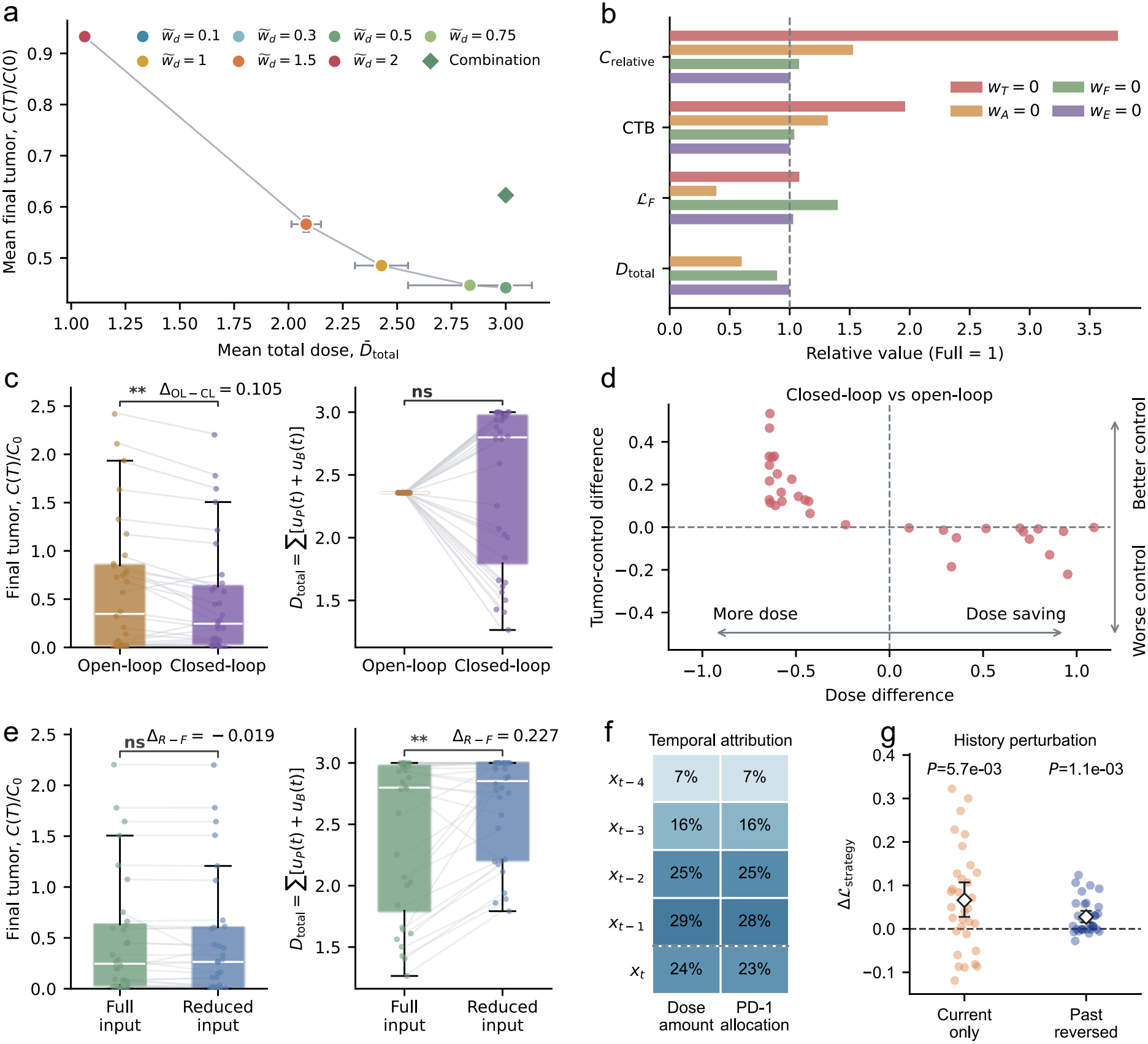
Efficacy–dose trade-offs and history-aware individualized dosing. **a**, Cohort-mean final relative tumor burden and total dose across normalized dose-penalty weights 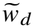. Error bars indicate s.d. of cohort means across training runs. Fixed combination treatment is shown for reference. **b**, Objective-component ablations showing outcome metrics relative to the full-objective strategy (Full = 1). *ℒ*_*F*_ denotes the functional preservation penalty. **c**, Paired comparison of final tumor burden and total dose between individualized dosing and a validation-derived fixed open-loop schedule in 32 test virtual patients. **d**, Patient-level differences in tumor burden and total dose, calculated as open-loop minus individualized dosing. **e**, Comparison of full-input and retrained reduced-input strategy networks for final tumor burden and total dose. **f**, Integrated-gradient attribution of current and historical observations to dose amount and anti-PD-1 allocation. **g**, Changes in strategy loss after replacing historical observations with the current state or reversing their temporal order. Points show mean changes for each validation patient across training runs. Diamonds and intervals show means and 95% bootstrap confidence intervals. *P* values are from two-sided Wilcoxon signed-rank tests. In **c,e**, outcomes were averaged across runs within each patient before paired analysis. Boxes show medians and interquartile ranges, whiskers extend to 1.5 times the interquartile range, and lines connect paired patient outcomes. Significance markers indicate Holm-adjusted two-sided paired *t* tests.

To assess the benefit of individualized dosing, we compared the strategy network with a fixed open-loop schedule constructed from the mean daily doses across validation patients. Across 32 test virtual patients, individualized dosing reduced mean final relative tumor burden from 0.590 to 0.485 (adjusted *P* = 0.00211; Fig. 5c), while mean total dose remained similar (2.357 versus 2.428 units). Patient-level comparisons revealed heterogeneous efficacy–dose trade-offs, with larger improvements in tumor control often accompanied by higher doses for individual patients (Fig. 5d). These results indicate that individualized dosing improved average tumor control without substantially increasing drug use.

To assess performance with limited state measurements, we retrained the strategy network using reduced state inputs. The reduced-input strategy used more drug than the full-input strategy (difference 0.227 normalized units, adjusted *P* = 0.00224). The final relative tumor burden differed by −0.019 (reduced minus full, adjusted *P* = 0.275, Fig. 5e). Temporal attribution analysis showed that the four preceding observations accounted for 76.4% and 76.8% of the attribution to dose amount and anti-PD-1 allocation, respectively (Fig. 5f). Replacing historical observations with the current state or reversing their order increased mean strategy loss by 0.0661 and 0.0275, respectively (Fig. 5g), highlighting the strategy network’s use of treatment history and temporal ordering. Additional feature-attribution results are provided in Supplementary Fig. S6e.

### 2.7 Benchmarking reveals efficacy–computation trade-offs

To benchmark DiFCoN, we compared it with fixed combination treatment and four optimization approaches: gradient-based trajectory optimization, derivative-free CMA-ES (Ros and Hansen, 2008), model predictive control (MPC) (Mayne et al., 2000) and soft actor–critic (SAC) reinforcement learning (Haarnoja et al., 2018). Gradient optimization and CMA-ES optimize complete dosing schedules for individual patients, while MPC repeatedly optimizes over a moving horizon. In contrast, DiFCoN and SAC learn reusable dosing strategies across heterogeneous virtual patients, generating treatment actions without requiring explicit patient-specific model parameters during deployment. All methods were evaluated under the same dose constraints and optimization objective (see Methods).

DiFCoN achieved a lower mean strategy loss than fixed combination treatment (2.167 versus 2.571), gradient optimization, MPC and SAC (Supplementary Fig. S7c; Supplementary Table S5). CMA-ES achieved the lowest mean loss (2.064, adjusted *P* = 0.000220 versus DiFCoN). Compared with DiFCoN, CMA-ES had a higher mean final tumor burden and a lower mean total dose. The respective values were 0.493 versus 0.486 (adjusted *P* = 1.00) and 2.036 versus 2.427 (adjusted *P* = 0.141, Fig. 6a). SAC achieved a slightly lower mean final relative tumor burden than DiFCoN (0.474 versus 0.486), but used the full three-unit dose budget compared with 2.427 units for DiFCoN. Patient-level comparisons further revealed differences in tumor control and drug use across methods (Fig. 6b,c), reflecting different efficacy–dose trade-offs.

**Figure 6:**
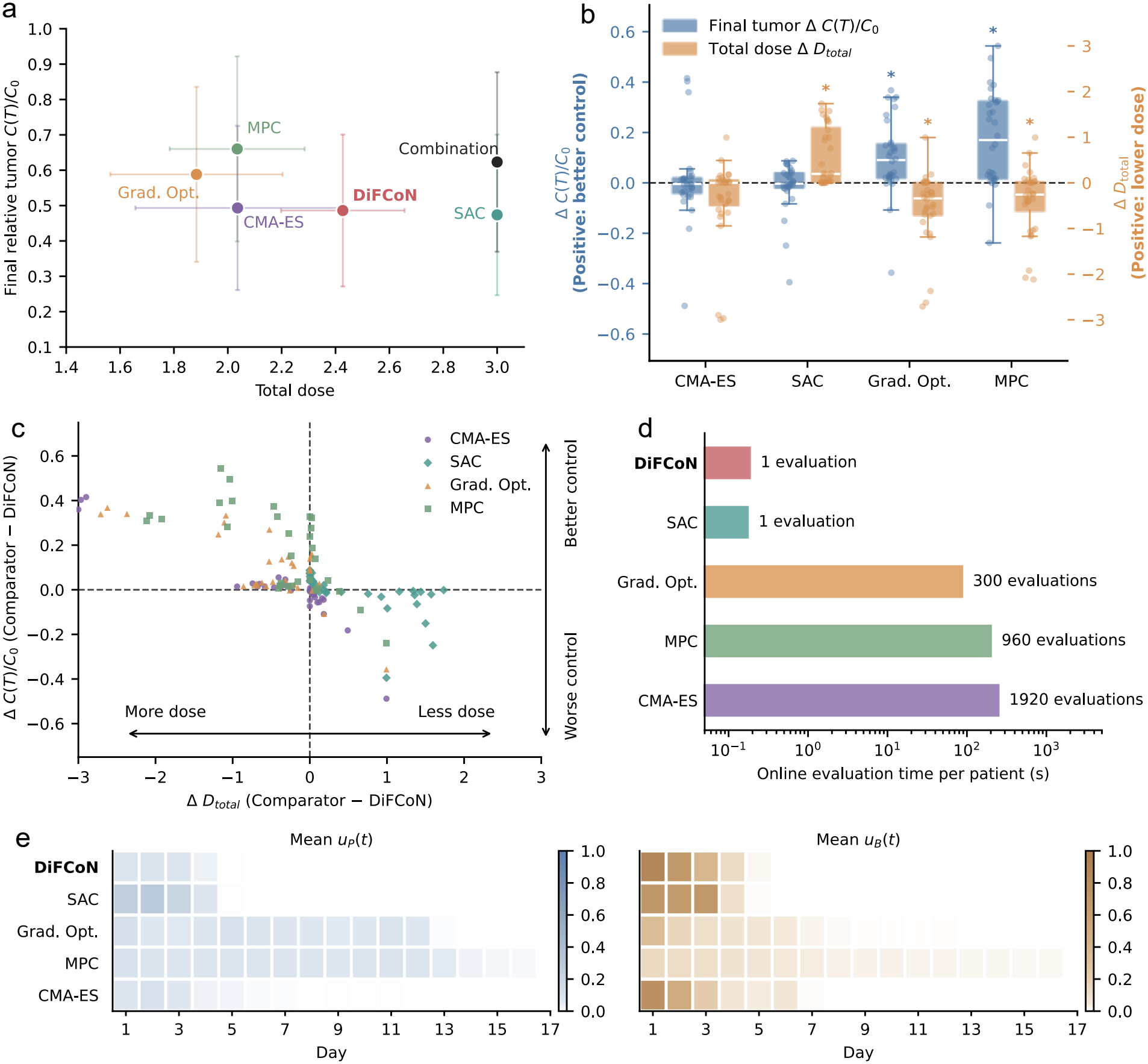
Comparative dosing outcomes and computational efficiency. Outcomes were averaged across benchmark runs within each patient in a separate benchmark evaluation. **a**, Mean final relative tumor burden and total dose across 32 test virtual patients, with 95% confidence intervals. **b**, Paired comparator-minus-DiFCoN differences in final tumor burden (blue) and total dose (orange). Positive values favor DiFCoN. Boxes show medians and interquartile ranges, whiskers extend to 1.5 times the interquartile range, and points represent individual patients. Asterisks indicate significant Holm-adjusted paired comparisons. **c**, Patient-level differences in final tumor burden and total dose, using the same sign convention. **d**, Mean online evaluation time per patient on a logarithmic scale. Labels indicate the number of simulator objective evaluations; offline training is excluded. **e**, Mean daily anti-PD-1 and anti-4-1BB doses across optimization methods.

The two pretrained strategies, DiFCoN and SAC, generated dosing schedules substantially faster than gradient optimization, MPC and CMA-ES (Fig. 6d). Notably, CMA-ES optimized a separate schedule for each test virtual patient using a simulator with known patient-specific parameters, whereas DiFCoN and SAC generated treatment decisions without explicitly requiring these parameters or repeated patient-specific optimization. DiFCoN concentrated both drugs early, with mean doses peaking on day 1 for anti-4-1BB and day 2 for anti-PD-1. Gradient optimization and MPC distributed doses more broadly over time (Fig. 6e). These results highlight the computational efficiency and reduced parameter dependence of pretrained strategies.

## 3 Discussion

We developed MultiNeD–DiFCoN to learn tumor–immune dynamics from multiscale data and guide adaptive combination-immunotherapy dosing. MultiNeD reproduced and predicted cellular-state distributions and tumor trajectories, and inferred the directions of CD8^+^ T cell functional-state evolution. SW-CD8, calculated with fixed mouse-derived program sensitivity weights, was associated with overall survival in TCGA-SKCM. Using the calibrated model, DiFCoN learned history-aware dosing strategies that improved tumor control and reduced drug use compared with fixed combination treatment in heterogeneous virtual patients. Feedback dosing also improved tumor control over a fixed open-loop schedule at a similar mean dose. Varying dose penalties revealed efficacy–dose trade-offs. Once trained, DiFCoN generated individualized treatment decisions at low online computational cost without requiring patient-specific mechanistic parameters or repeated patient-specific optimization.

The current model does not explicitly account for spatial organization within the tumor microenvironment. Future models could incorporate spatial transcriptomic data during training to account for cell locations and spatial interactions (Huizing et al., 2026; Peng et al., 2026). In addition, cellular states are represented using transcriptomic data alone, which may not fully capture cellular function. Integrating multi-omics data could provide a more complete representation of cellular states and improve predictive accuracy (Zhang et al., 2026b).

## 4 Methods

### 4.1 Data sources and biologically interpretable CD8^+^ T cell functional-state representation

We analyzed processed longitudinal CD8^+^ T cell scRNA-seq data and tumor-volume measurements from the B16-OVA/OT-I mouse model reported by Barboy et al. (2024). The single-cell dataset comprised 52,731 tumor-associated CD8^+^ T cells across 21 treatment–time distributions from control, anti-PD-1, anti-4-1BB and combination treatment groups. These distributions were connected by 20 directed transitions for neural dynamics training. Tumor-volume data comprised 150 measurements collected on experimental days 1, 4, 6, 10, 14 and 17. The two datasets were aligned by treatment and experimental day, without pairing individual cells with tumor-volume measurements. Experimental day 1 corresponded to tumor day 11 in the original study.

We represented CD8^+^ T cells using gene-program scores, providing a more direct functional interpretation of cellular states and their evolution than dimensionality reduction methods such as principal component analysis (PCA). Program scores were derived from the seven programs in the source gene-weight table (Barboy et al., 2024). For each program, a score was calculated from normalized log-expression using normalized weights for the top 50 genes. The naive-like, memory-like and naive-Il7r scores were averaged to define the precursor score. Together with activation, early effector, cytotoxic and dysfunction, these scores formed a five-dimensional functional-state vector **z** ∈ ℝ^5^. Full-data analyses used pooled reference means and standard deviations. For cellular-state and tumor-volume holdout evaluation, these statistics were estimated from training cells within each fold and applied to both training and held-out cells.

### 4.2 Multiscale tumor–immune modeling by coupling neural differential equations with mechanistic models

The multiscale model couples a treatment-conditioned neural differential equation for CD8^+^ T cell functional-state evolution with mechanistic equations for tumor growth, CD8^+^ T cell abundance and drug exposure. Let *N*(*t*) denote effective CD8^+^ T cell abundance relative to its calibration baseline, with *N*(*t*_0_) = 1. And its density *ρ*(*t*, **z**) satisfies 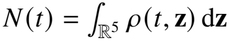 The normalized state distribution is *p*(*t*, **z**) = *ρ*(*t*, **z**)/*N* (*t*). Mean per-cell activity is defined as 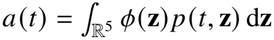, where *ϕ*(**z**) specifies the functional activity of each cellular state. A continuum description of transport and additive cellular influx is (Düll et al., 2024)

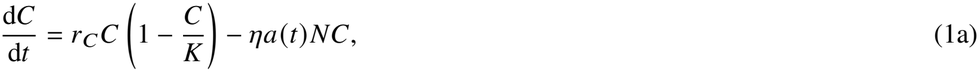

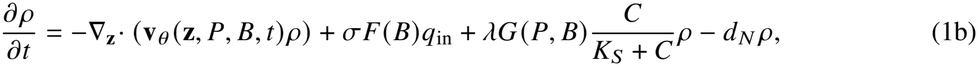

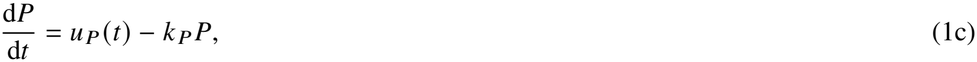

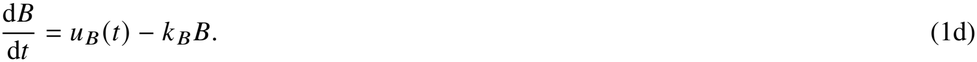

Here *C* denotes tumor-volume, while *P* and *B* represent dimensionless, normalized drug exposures for anti-PD-1 and anti-4-1BB, respectively. Tumor growth follows logistic dynamics with growth rate *r*_*C*_ and carrying capacity *K*, while immune-mediated killing depends on normalized CD8^+^ T cell abundance *N* and mean functional activity *a*(*t*), scaled by the killing coefficient *η*. The CD8^+^ T cell density equation combines neural transport through functional-state space, influx from the distribution *q*_in_(**z)**, antigen-dependent proliferation and cell loss. The influx rate *σ* is defined on the normalized abundance scale. The parameters *λ* and *d*_*N*_ govern proliferation and loss, respectively, while the Michaelis–Menten term *C*/(*K*_*S*_ + *C*) describes tumor-driven stimulation of CD8^+^ T cell proliferation, with *K*_*S*_ denoting the half-saturation tumor-volume. Time is measured in days and *C, K* and *K*_*S*_ in mm^3^. The variables *N, ρ*, **z**, *a, P* and *B* are dimensionless. The rates *r*_*C*_, *η, σ, λ, d*_*N*_, *k*_*P*_ and *k*_*B*_ have units day^−1^.

Drug effects on CD8^+^ T cell influx and proliferation are represented by

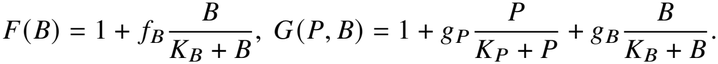

The coefficients *f*_*B*_, *g*_*P*_ and *g*_*B*_ determine the drug-effect magnitudes, while *K*_*P*_ and *K*_*B*_ are the half-saturation exposure scales. Assuming that *q*_in_ integrates to one and that the net transport flux vanishes at the boundary of functional-state space, integration of equation (1b) gives

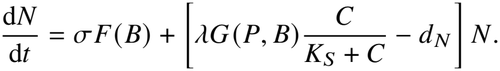

This abundance equation is used in the numerical simulator. Total CD8^+^ T cell activity on the normalized abundance scale is *A*_CD8_(*t*) = *a*(*t*) *N* (*t*), giving the tumor-killing term −*ηA*_CD8_(*t*)*C* (*t*).

Cellular-state evolution is governed by a treatment-conditioned neural drift field,

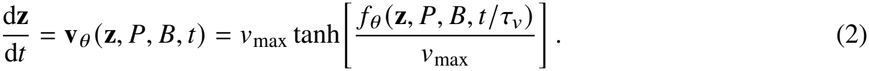

Here *θ* denotes the neural-network parameters, *v*_max_ bounds the drift velocity and *τ*_*v*_ scales the time input. The function *f*_*θ*_ is parameterized by a multilayer perceptron with SiLU activations. It receives cellular states, drug exposures and time as inputs and predicts the rates of change of the five functional program scores (Chen et al., 2018). Network architecture and training settings are provided in Supplementary Methods, “Neural drift pretraining and multiscale joint calibration settings”.

Drug exposures follow equations (1c) and (1d), where *u*_*P*_(*t*) and *u*_*B*_(*t*) represent dosing inputs and *k*_*P*_ and *k*_*B*_ are the corresponding decay rates. Doses are modeled as instantaneous inputs,

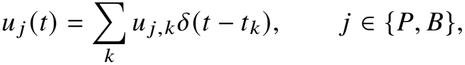

where *δ* is the Dirac delta function. Drug exposure increases upon dosing and decays exponentially between doses. The experimental schedules included unit anti-PD-1 doses on days 1 and 4 and a unit anti-4-1BB dose on day 2. Drug decay rates and exposure settings are provided in Supplementary Methods.

CD8^+^ T cell functional activity is calculated from the program scores using *ϕ*(**z**) = softplus[**w**^T^**r**(**z**)]. For *M* (*t*) particles with normalized weights *ω*_*i*_ (*t*) ≥ 0 and ∑_*i*_ *ω*_*i*_ (*t*) = 1, mean activity is

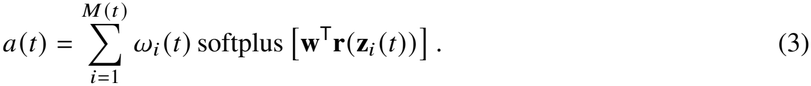

Here **r**(**z)** denotes the transformed program scores, with each component defined as *r*_*j*_ (**z)** = clip [(*z*_*j*_ − *ℓ*_*j*_) / (*h*_*j*_ − *ℓ*_*j*_ + *ϵ*_*r*_), 0, 1]. The bounds *ℓ*_*j*_ and *h*_*j*_ are the lower and upper reference quantiles for program *j*, and *ϵ*_*r*_ stabilizes the normalization. The fixed coefficients **w** follow the five-program order defined above. Functional activity is calculated for each particle before averaging, preserving the influence of cellular heterogeneity on the nonlinear activity function. Quantile levels, activity coefficients and numerical settings are provided in Supplementary Methods, “Activity mapping, mechanistic parameters and numerical settings”. The neural and mechanistic components are subsequently calibrated jointly against cellular-state distributions and tumor-volume trajectories.

### 4.3 Particle-based implementation of the coupled neural–mechanistic model

We approximated the normalized state distribution *p* (*t*, **z**) d**z** by the weighted empirical measure 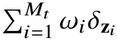, with particle masses *m*_*i*_ = *N*_*t*_*ω*_*i*_. Transport and mass updates were separated, following the weighted-particle splitting approach for structured populations (Lindow et al., 2025). The empirical inflow distribution *q*_in_ contained 479 high-precursor states from control day 1.

For a step of length *h*, define *g*_*t*_ = *λG*(*P*_*t*_, *B*_*t*_) *C*_*t*_ / (*K*_*S*_ + *C*_*t*_) − *d*_*N*_ and *s*_*t*_ = *σF*(*B*_*t*_). Existing particles were transported by the neural drift, their masses were updated, and *L* independently sampled inflow particles were appended:

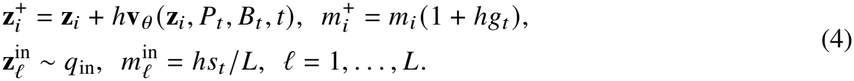

Their combined mass gives *N*_*t*+*h*_ = *N*_*t*_ (1 + *hg*_*t*_) + *hs*_*t*_ . Dividing each mass by *N*_*t*+*h*_ gives the updated particle weights. We used *L* = 1 per integration step, sampled with replacement, so that *M*_*t*+*h*_ = *M*_*t*_ + 1. Program means, activity and distributional losses were calculated with these weights. MultiNeD and DiFCoN used the same update with a step size of 0.1 day; shorter final steps reached requested observation times exactly.

### 4.4 Neural drift pretraining with local and rollout optimal-transport losses

We pretrained the treatment-conditioned neural drift network using optimal transport to match predicted and observed cell-state distributions in unpaired longitudinal single-cell data, with a debiased transport cost as the matching loss. For particle sets *X* = {**z**_*i*_} and *Y* = {**y**_*j*_}, the pairwise cost was defined as 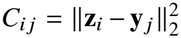. An entropy-regularized transport coupling *π*_*ε*_ with uniform marginals was computed using log-domain Sinkhorn iterations. The transport cost and its debiased form were defined as

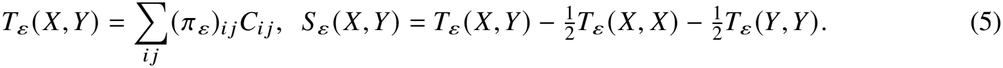

Entropy regularization was used to compute the coupling but was excluded from the evaluated transport cost. Thus, *S*_*ε*_ differs from the standard entropy-inclusive Sinkhorn divergence (Feydy et al., 2019).

Drift pretraining combined local and rollout optimal-transport losses to constrain both short-term transitions and longer-term cellular-state evolution. The local loss compared particles propagated between consecutive sampling times with the corresponding observed distributions. The rollout loss compared distributions propagated from the control day 1 state under each treatment schedule with observations at subsequent time points. The pretraining objective was

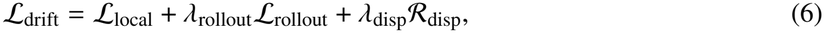

where ℛ_disp_ penalizes mean squared particle displacement during local and rollout updates, and *λ*_rollout_ and *λ*_disp_ control the corresponding loss contributions. In each epoch, we updated the network first over shuffled local transitions and then over treatment-specific rollouts, using Euler integration and AdamW optimization (Loshchilov and Hutter, 2019). Loss coefficients, particle counts, integration steps and optimization settings are provided in Supplementary Methods. The pretrained drift network provided the initial neural parameters for subsequent joint calibration of the coupled neural–mechanistic model.

### 4.5 Multiscale joint calibration using optimal-transport and tumor-volume fitting losses

We jointly calibrated the coupled neural–mechanistic model using a multiscale objective combining an optimal-transport loss for cellular-state distributions with a tumor-volume fitting loss. Starting from the pretrained drift field, we jointly optimized the drift network and nine mechanistic parameters *r*_*C*_, *K, η, σ, λ, K*_*S*_, *f*_*B*_, *g*_*B*_, *g*_*P*_. Calibration used cellular-state distributions and tumor-volume trajectories, with *N*(*t*_0_) = 1 fixed. The fitted parameters were shared across the four treatment groups. The CD8^+^ T cell loss rate *d*_*N*_, exposure scales *K*_*P*_, *K*_*B*_ and activity coefficients in equation (3) were held fixed. Positive parameters were represented using softplus or exponential transformations, with bounds enforced during optimization. Fixed values and parameter bounds are provided in Supplementary Methods.

The cellular loss ℒ_*z*_ compared weighted simulated distributions propagated from control day 1 with observed distributions using equation (5). The transport marginals used normalized particle weights for the predicted distributions and uniform weights for the observed cells. Costs were averaged over measurement times within each treatment and then across treatments. To account for differences in tumor-volume variation across treatments, we defined a normalized tumor-volume fitting loss,

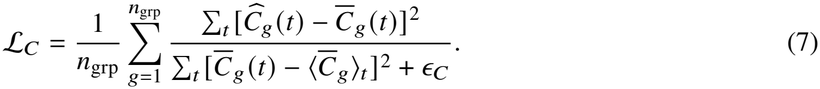

Here *n*_grp_ is the number of treatment groups, 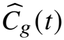 and 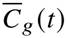 are the predicted and observed mean tumor-volumes, and 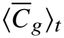 denotes the temporal mean of the observed volumes. The constant *ϵ*_*C*_ stabilizes the normalization. The multiscale joint objective was ℒ_joint_ = ℒ_*z*_ + *λ*_*C*_ ℒ_*C*_, where *λ*_*C*_ balances cellular-distribution matching and tumor-volume fitting.

Joint optimization used AdamW with separate learning rates for the neural drift and mechanistic parameters, together with a plateau-based learning-rate schedule. For the program-mean reconstruction in Fig. 2d, *R*^2^ was calculated from a least-squares linear fit of predicted versus observed means, whereas MAE was calculated directly between the paired values. Calibration weights and optimization settings are detailed in Supplementary Methods.

### 4.6 Leave-one-time-point-out evaluation and benchmarking

In leave-one-time-point-out evaluation, each fold withheld one time point from one treatment group. For CD8^+^ T cell functional states, the six folds covered control days 4 and 6, anti-PD-1 days 4 and 6, anti-4-1BB day 6 and combination day 6. For each fold, the target distribution and all training transitions involving it were excluded, and models were fitted to the remaining data. For held-out evaluation, program-score means, standard deviations and the quantiles defining the [0, 1] evaluation scale were estimated using only training cells within each fold. Activity-mapping quantiles in tumor-volume holdout fits were likewise estimated from the training cells. Additional evaluation settings are provided in Supplementary Methods.

We compared the neural drift module of MultiNeD with six alternative methods: OT-CFM (Tong et al., 2024), MIOFlow (Huguet et al., 2022), TIGON (Sha et al., 2024), linear shift, persistence and entropic OT. For each fold, the MultiNeD drift network was initialized and trained using only the remaining single-cell distributions and their temporal transitions. The first three methods were adapted to the same treatment-conditioned prediction task using cellular states, time and binary indicators of anti-PD-1 and anti-4-1BB treatment, while retaining their original training objectives. TIGON was not provided with ground-truth growth rates. Prediction accuracy was evaluated using the debiased transport cost (equation (5)), energy distance, program-mean MAE and empirical Wasserstein-1 distance. Wasserstein-1 was computed using Euclidean costs and the POT solver (Flamary et al., 2021). The six held-out folds were the units for comparing methods (Fig. 2e and Supplementary Table S1).

For the tumor-volume evaluation, we separately held out measurements on days 4, 10, 14 and 17 in each of the four treatment groups, together with the corresponding cellular distributions when available. This yielded 16 held-out settings. When a corresponding cellular distribution was excluded, the drift network was pretrained using the remaining single-cell data; otherwise, the network pretrained on the full single-cell dataset was used. With the drift network fixed, the mechanistic parameters were optimized using both the remaining cellular distributions and tumor-volume data.

Tumor-volume errors were summarized using the mean absolute error (MAE) between predicted and observed treatment means. For each treatment group, MAE was calculated across the four separately excluded days and averaged across fits. Training-objective ablations, including local-only, rollout-only and no-pretraining variants, were evaluated separately on the full dataset, with both the drift network and mechanistic parameters jointly optimized (Fig. 2f; Supplementary Table S2). In both stages, local-only started each simulation from an observed cell-state distribution and compared the prediction with the observed distribution at the next sampling time. Rollout-only compared later observations with predictions propagated from control day 1 during both pretraining and joint calibration. No-pretraining started joint calibration with an untrained drift network and used the same joint objective as the full model. All variants retained the tumor-volume loss during joint calibration.

### 4.7 CD8^+^ T cell functional-state velocity and diffusion-map visualization

The learned neural drift defines the CD8^+^ T cell functional-state velocity. Each component describes how fast a functional program score increases or decreases. To visualize treatment-dependent CD8^+^ T cell dynamics, we constructed a shared diffusion-map embedding (Coifman and Lafon, 2006) from 10,158 observed five-dimensional functional states. A nearest-neighbor Gaussian affinity graph was constructed from standardized program scores, followed by graph symmetrization and density normalization. The diffusion coordinates were weighted by their eigenvalues, oriented using program-score correlations and scaled to unit standard deviation. Simulated cellular states were projected into the same embedding using Nyström extension. Additional graph and projection settings are provided in Supplementary Methods, “CD8^+^ T cell functional-state velocity visualization and predicted distributions”.

Simulated trajectories from days 1–6 were summarized using longitudinal pseudocells formed by 18 fixed particle-index groups per treatment and simulation. Projected coordinates were averaged using normalized particle weights within each group at each sampling time (Fig. 3a). Treatment-specific ellipses were constructed using robust Mahalanobis-distance contours to summarize the distributions of projected states.

To visualize the directions of functional-state evolution, we projected the learned functional-state velocity field onto the shared diffusion-map embedding. Let Φ denote the projection from the five-dimensional functional-state space to the diffusion coordinates. The projected functional-state velocity was approximated by

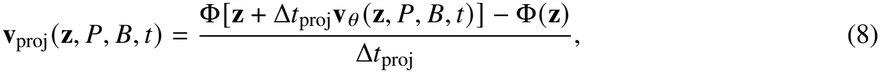

where Δ*t*_proj_ is a short projection step. For each treatment, projected functional-state velocities were averaged using particle weights within each group and pooled over early time points on a spatial grid. Interpolation, support masking and Gaussian smoothing were applied to generate the streamlines (Fig. 3b). Here, projected functional-state velocity denotes the projection of the full five-dimensional neural drift evaluated along the coupled simulated dynamics, the displayed vectors describe neural transport, with influx represented separately by appended particles.

### 4.8 Model-based program sensitivity analysis and SW-CD8 construction

To quantify the sensitivity of model-predicted tumor burden to individual CD8^+^ T cell functional programs, we perturbed each program score within the calibrated coupled neural–mechanistic model and evaluated changes in cumulative tumor burden (CTB), defined as the time-averaged relative tumor-volume,

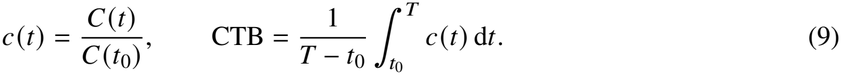

Here *t*_0_ and *T* denote the beginning and end of the evaluation interval, and CTB was calculated using trapezoidal integration. At each intervention day, one program coordinate was shifted by ±*δ* in standardized units, while the other coordinates, tumor-volume, normalized CD8^+^ T cell abundance and particle weights remained unchanged. Baseline and perturbed simulations used the same saved sequence of incoming-particle draws. For program *j*, treatment *g* and intervention day *k*, the sensitivity in each simulation was calculated as

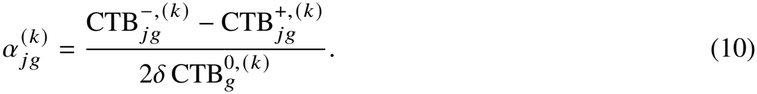

Here superscripts −, + and 0 denote negative, positive and unperturbed simulations, respectively. We averaged the sensitivities across intervention days and simulations to obtain *α*_*jg*_. Positive weights indicate that increasing a program score reduces model-predicted tumor burden. The reference perturbation magnitude was *δ* = 0.5, with additional magnitudes used for sensitivity analysis. Further details are provided in Supplementary Methods, “Model-based program sensitivities under different treatments”.

We combined the model-derived program sensitivity weights *α*_*jg*_ with a standardized five-program score vector (**Z**) to construct the sensitivity-weighted CD8^+^ T cell score (SW-CD8):

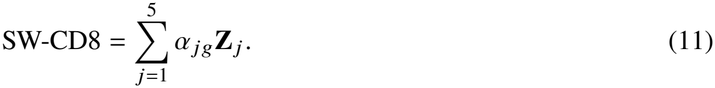

The sensitivity weights retained their original magnitudes and were fixed for human analyses. Control-derived weights were applied to TCGA-SKCM, while anti-PD-1-derived weights were used for the treated melanoma cohort and longitudinal comparison. These sensitivity weights are distinct from the activity coefficients **w** in equation (3).

### 4.9 Mapping SW-CD8 to human cohorts and longitudinal comparison

We transferred SW-CD8 to human cohorts using ortholog-mapped program genes and fixed mouse-derived sensitivity weights. We mapped mouse genes used for functional program scoring to their human orthologs using HCOP. When a mouse gene matched multiple human genes, its weight was divided among them and renormalized over the genes available in the human data. For genes shared across multiple programs, their contributions were summed when calculating the final score. Gene expression and program scores were standardized using means and standard deviations from the reference population of each human cohort. We then calculated SW-CD8 using the program sensitivity weights obtained from the perturbation analysis.

For the longitudinal analysis, we used non-naive CD8^+^ T cells from four treatment-naive patients receiving anti-PD-1 in GSE272734 (Wang et al., 2024), each sampled at baseline and four follow-up visits. Gene expression and program scores were standardized against baseline reference means and standard deviations estimated with equal weighting across the four patients. For each patient, SW-CD8 was averaged across CD8^+^ T cells at each visit, and changes were calculated relative to the patient’s baseline. The mean changes and standard errors were then calculated across the four patients. Further details are provided in Supplementary Methods, “Longitudinal SW-CD8 changes in patients and simulations”.

For the simulated control and anti-PD-1 trajectories, we calculated SW-CD8 using sensitivity weights obtained under anti-PD-1 treatment. At each time point, we calculated the change in SW-CD8 from baseline for each group. We then subtracted the control-group change from the anti-PD-1 change and averaged the difference across simulations. Mouse days 1–8 and the five human visits were separately scaled to [0, 1] to compare temporal trends in SW-CD8 changes between simulated trajectories and patient observations.

### 4.10 Gene-level decomposition and functional enrichment of SW-CD8

To connect model-derived program sensitivities with gene-level contributions to SW-CD8, we calculated gene coefficients using the program sensitivity weights obtained under the control condition. For each gene *g*, the coefficient of standardized gene expression was defined as

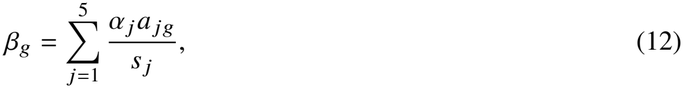

where *α*_*j*_ is the sensitivity weight of program *j, a*_*jg*_ is the weight of gene *g* in that program, and *s*_*j*_ is the standard deviation of the corresponding program score. For genes shared across multiple programs, their contributions were summed. Genes with zero expression variance were excluded. We ranked genes by the absolute values of their coefficients and selected the eight largest positive and eight most negative coefficients for visualization. The same ranking was used to select genes for the reduced-score analyses described below.

Functional enrichment was performed separately for genes with positive and negative coefficients using one-sided Fisher exact tests. Genes with variable expression in TCGA-SKCM were used as the background. We tested GO Biological Process 2025, Reactome Pathways 2024 and MSigDB Hallmark 2020, with Benjamini–Hochberg correction applied within each database and coefficient-sign group. Eight representative terms were selected from the enrichment results for visualization. Gene ratios were calculated as the number of overlapping genes divided by the total number of genes in each group.

### 4.11 Survival analysis of SW-CD8

We assessed the survival associations and discrimination of SW-CD8 while keeping its model-derived program weights fixed. TCGA-SKCM gene-expression and survival data were obtained from UCSC Xena (Akbani et al., 2015; Goldman et al., 2020). One tumor sample was retained per patient, with 469 samples used for gene and program-score standardization. Overall-survival analysis included 455 patients (220 events), including a metastatic subset of 359 patients. Patients were divided into high- and low-score groups at the median SW-CD8 (*n* = 228 and 227, respectively), and survival differences were assessed using Kaplan–Meier analysis and a two-sided log-rank test.

The independent anti-PD-1 melanoma cohort from Liu et al. (2019) included 104 pretreatment tumor RNA-seq samples. Gene expression was log-transformed, and gene expression and program scores were standardized as described in Supplementary Methods. Separate Cox proportional hazards models assessed the associations of SW-CD8 with progression-free survival (73 events) and overall survival (52 events). Hazard ratios were reported per standard deviation of SW-CD8, with 95% confidence intervals and two-sided Wald *P* values.

To evaluate survival discrimination, we compared the fixed SW-CD8 with Ridge Cox models trained on human survival data. The Ridge models used the five program scores, all mapped genes, or the top 10, 20 and 50 genes selected using the coefficients defined above. Models were evaluated using five-fold cross-validation, with four-fold cross-validation for parameter selection within each training set. Harrell’s C-index was calculated from held-out predictions for the Ridge models and from the negative of SW-CD8, whose weights were not fitted to human survival data (Supplementary Table S3).

We also evaluated reduced versions of SW-CD8 using the top 10, 20 and 50 genes while retaining their original coefficients. Their agreement with the full score was assessed using Pearson correlation in 469 tumors and 368 metastatic samples. Survival discrimination was evaluated in 455 patients and the metastatic subset of 359 patients, with confidence intervals for the C-indices estimated using patient-level bootstrap resampling (Supplementary Table S3).

### 4.12 DiFCoN architecture and training through the coupled neural–mechanistic model

The Differentiable Feedback–Control Network (DiFCoN) combines current-state information with tumor–immune and treatment history to generate individualized dosing decisions. To train and evaluate this network, we generated heterogeneous virtual patients by varying initial conditions and selected parameters of the calibrated coupled neural–mechanistic model. Latin hypercube sampling was used to generate 128 training, 32 validation and 32 test patients. Initial tumor burden relative to carrying capacity was sampled on a linear scale, while multipliers for initial CD8^+^ T cell abundance, tumor growth, CD8^+^ T cell-mediated killing, influx and antigen-dependent proliferation were sampled on a logarithmic scale. The neural drift network and remaining model parameters were kept fixed. Sampling ranges are provided in Supplementary Methods, “Virtual cohorts and DiFCoN architecture”.

At each dosing decision *t*_*k*_, the strategy network received an input vector containing the current tumor–immune state and treatment information,

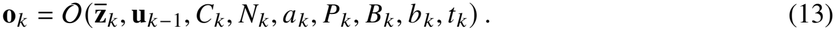

Here 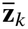 denotes the particle-weighted mean functional program scores, **u**_*k*−1_ the previous drug doses, *C*_*k*_ the tumor-volume, *N*_*k*_ the normalized CD8^+^ T cell abundance, *a*_*k*_ the mean CD8^+^ T cell activity, *P*_*k*_ and *B*_*k*_ the drug exposures, and *b*_*k*_ the remaining dose budget. The full input contained 16 features, including tumor-volume and normalized CD8^+^ T cell abundance, together with their ratios to patient-specific initial values, but did not include patient-specific model parameters. The network used the most recent *H* observations, including the current one, with the first observation repeated to initialize the history. We also trained a reduced-input network using six features: previous drug doses, absolute and relative tumor-volume, remaining dose budget and time. Feature transformations and history length are specified in Supplementary Methods, “DiFCoN observation transforms and differentiable model rollouts” and “Virtual cohorts and DiFCoN architecture”, respectively.

DiFCoN consisted of two branches (Fig. 1C). A temporal convolutional branch used residual convolutions and average pooling to extract information from the observation history, while a fully connected branch processed the current observation. The outputs of both branches were concatenated and passed through a shared hidden layer to determine the total daily dose and its allocation between the two drugs. Network dimensions and regularization settings are provided in Supplementary Methods.

### 4.13 Differentiable DiFCoN training through coupled neural–mechanistic model rollouts

We trained DiFCoN through rollouts of the calibrated coupled neural–mechanistic model, linking dosing decisions to subsequent tumor–immune dynamics. Loss gradients were backpropagated through the simulated trajectories to update DiFCoN, while the calibrated model parameters remained fixed. DiFCoN selected doses at *n* daily decision times starting from *t*_0_, with treatment outcomes evaluated at *T*. Doses were subject to a daily total limit *d*_max_, individual drug limits *d*_*P*_ and *d*_*B*_, and a total treatment budget *D*_max_. Let *b*_*k*_ denote the remaining budget before decision *k*, with *b*_1_ = *D*_max_. The network produced two outputs, *ℓ*_*D*_ and *ℓ*_*P*_, which determined the total dose and its allocation between the two drugs:

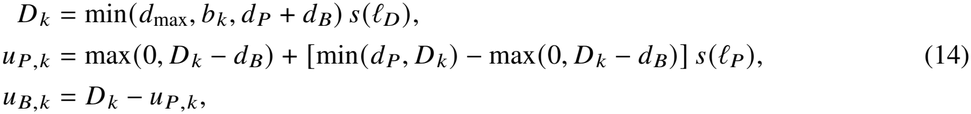

where *s*(·) is the logistic sigmoid. We updated the remaining budget as 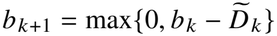 using the total administered dose 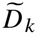 after the numerical adjustment described in the Supplementary Methods.

Drug exposures were initialized at zero and updated according to equations (1c) and (1d) following each daily dose. These exposures affected both the neural drift and reaction terms, while the tumor–immune dynamics were simulated using 0.1-day Euler steps and the weighted-particle update in equation (4). The updated state and remaining budget were incorporated into the next observation, and the observation history was updated before DiFCoN selected the next dose. Further details on drug administration and numerical simulation are provided in Supplementary Methods.

### 4.14 Multi-objective optimization balancing tumor control, CD8^+^ T cell function preservation and dosing cost

We trained DiFCoN using a weighted multi-objective loss to balance tumor control, preservation of CD8^+^ T cell functional activity and dosing cost. Tumor control was evaluated through the final relative tumor-volume 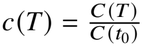 and cumulative tumor burden (CTB), defined in equation (9), capturing tumor burden at the end of treatment and throughout the evaluation interval.

To preserve CD8^+^ T cell functional activity, we defined a target *a*_★_ = max [0, *ρ*_*a*_*a* (*t*_0_)], where *ρ*_*a*_ specifies the target fraction of baseline activity. We calculated the mean activity 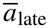 over the final interval [*T* − *τ*_*F*_, *T*] and penalized activity below this target as

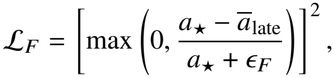

where *ϵ*_*F*_ is a small constant to prevent division by zero.

Dosing cost was represented by the total administered dose 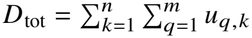, where *n* is the number of dosing decisions and *m* is the number of drugs. A complementary efficiency term ℒ_*E*_ favored greater baseline-relative tumor reduction per unit dose through a bounded sigmoid transformation, as detailed in Supplementary Methods. To impose a soft constraint on changes between consecutive doses, we included a dose-smoothness penalty: 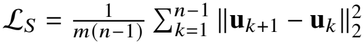.

The resulting multi-objective loss was

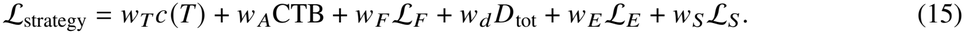

The nonnegative weights controlled the contribution of each term. For comparisons across different dose penalties, we used the rescaled weight 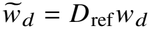, where *D*_ref_ is the reference dose. The loss coefficients, efficiency penalty and dose-weight settings are provided in Supplementary Methods.

We optimized DiFCoN by minimizing the mean loss across virtual patients using AdamW with gradient clipping and a learning-rate scheduler that reduced the learning rate when validation loss plateaued. The network parameters yielding the lowest validation loss were selected for testing. Paired comparisons used matched simulations. Additional training settings are provided in Supplementary Methods.

### 4.15 DiFCoN benchmarking, objective ablation and history dependence

We benchmarked DiFCoN against fixed schedules and alternative treatment-optimization methods, and assessed how its objective components and observation history affected dosing performance. Fixed anti-PD-1, anti-4-1BB and combination treatments followed the experimental dosing schedules. To assess the benefit of adjusting doses according to patient states, we averaged the daily doses generated by DiFCoN across validation patients and applied the resulting fixed schedule to test patients. Objective ablations separately removed the terminal tumor-burden term (*w*_*T*_ = 0), CTB term (*w*_*A*_ = 0), functional-activity term (*w*_*F*_ = 0) or dose-efficiency term (*w*_*E*_ = 0). In each case, the network was retrained with all remaining settings unchanged.

We further compared the strategy network with patient-specific gradient optimization, model predictive control (MPC), diagonal CMA-ES and soft actor–critic (SAC) (Haarnoja et al., 2018). All methods were evaluated on the same test patients using the same treatment objective and dose constraints. MPC optimized a moving window of five dosing decisions while evaluating the full treatment horizon. For SAC, the terminal reward used the common treatment objective, with discounting and entropy regularization during training. Computational time included model simulations and any optimization performed for individual patients, but excluded offline training. We also recorded the number of simulator-based objective evaluations required by each method. Implementation and evaluation settings are provided in Supplementary Methods.

To examine how DiFCoN used historical observations, we applied integrated gradients to the two network outputs controlling total dose and drug allocation. Attributions were calculated along a straight-line path from an all-zero input history to the observed history, with network parameters fixed. Using the validation patients, absolute attributions were averaged across patients, dosing decisions and trained networks. Contributions from individual time steps were normalized separately for each output to measure their relative importance. Feature-level attributions were also calculated by averaging their absolute values separately for the current observation and preceding observations. Numerical settings are provided in Supplementary Methods.

The importance of historical information was further assessed by modifying the input sequence without retraining the network. In the current-only setting, the current observation was repeated across all *H* time steps. In the reversed-history setting, the preceding *H* − 1 observations were reversed while the current observation was preserved. Treatment outcomes under these modified inputs were evaluated using the same patients and simulation settings as the original history.

### 4.16 Statistical analysis

Dosing strategies were compared using two-sided paired *t* tests, with outcomes averaged across runs for each virtual patient when applicable. Holm correction was applied to the three pairwise strategy comparisons within each outcome for the feedback and observation-input analyses, and to the optimization benchmark comparisons. The reference strategy comparisons in Fig. 4a–d used unadjusted *P* values. Historical-input interventions were evaluated using two-sided Wilcoxon signed-rank tests, with bootstrap confidence intervals for mean differences. The six cellular holdout folds were the units for paired *t* tests with Holm correction. Wasserstein-1 distances were reported descriptively.

## Code availability

The source code, model and policy checkpoints, and reproduction materials for MultiNeD–DiFCoN are publicly available at https://github.com/TfWang1999/MultiNeD_DiFCoN.

## Data availability

Mouse single-cell RNA-seq data from Barboy et al. (2024) are available from GEO under accession GSE249630. Tumor-volume data and functional program definitions were obtained from the original study and its accompanying materials. Human longitudinal CD8^+^ T cell data from the anti-PD-1 cohort are available from GEO under accession GSE272734 (Wang et al., 2024). Gene-expression and clinical data for the anti-PD-1 melanoma cohort were obtained from Supplementary Data 2 and Supplementary Table 1 of Liu et al. (2019). TCGA-SKCM gene-expression and survival data were obtained from UCSC Xena (Akbani et al., 2015; Goldman et al., 2020).

## Acknowledgements

We would like to acknowledge members of the ZouLab at Wuhan University for valuable discussions. This work was supported by the Major Research Plan of the National Natural Science Foundation of China (Grant No. 92374108) and the National Natural Science Foundation of China (Grant No. 62672361 and No. 12331018).

## Author contributions

X.Z. designed the research. T.W. performed the research; T.W. and H.M. analyzed data; Z.P. contributed to the biological interpretation. T.W., Z.P. and X.Z. wrote the paper.

## AI use statement

The research ideas and methodological design originated from the authors. Generative AI tools were used to assist with code development and improving manuscript clarity and grammar. The authors reviewed and verified all AI-assisted content and take full responsibility for the final work.

## Competing interests

The authors declare no competing interests.

## Additional information

Supplementary Information contains Supplementary Methods, Supplementary Results, Supplementary Figs. S1–S7 and Supplementary Tables S1–S6.

## Notes

### Competing Interest Statement

The authors have declared no competing interest.

