## Supplementary Information for "Dynamics-informed differentiable learning from multiscale data for adaptive combination therapy in cancer"


This Supplementary Information extends the cellular and tumor validation in main Fig. 2, the program interpretation and human analyses in main Fig. 3, and the dosing strategy experiments in main Figs. 4–6. Supplementary Figs. S1–S7 and Tables S1–S5 follow that order; Table S6 lists the fitted reaction parameters. A fitting or simulation seed denotes a computational repeat; human patients, held-out cellular distributions and virtual patients are specified separately as evaluation units.

#### 1 Supplementary Methods

##### 1.1 Mouse data, model fitting and evaluation units

The processed B16-OVA/OT-I dataset[1] contained 52,731 $CD8^+$ T cells across 21 treatment–time distributions and 20 directed transitions. The transitions linked successive observations within each treatment, with control day 1 providing a shared baseline for anti-PD-1 day 2 and anti-4-1BB and combination day 3. Cellular states were represented by five standardized program scores, as described in the main Methods. Tumor-volume data comprised 150 measurements on experimental days 1, 4, 6, 10, 14 and 17. Cellular and tumor observations were aligned by treatment and day. Full-data calibration consisted of neural drift pretraining followed by joint optimization of the drift network and mechanistic parameters. The training curves in Supplementary Fig. S1c,d show one run from each stage.

In the cellular leave-one-time-point-out evaluation, each fold withheld one time point from one treatment group. We selected treatment–day combinations with both single-cell and tumor-volume measurements and retained control day 1 as the common rollout baseline. The six folds covered control days 4 and 6, anti-PD-1 days 4 and 6, anti-4-1BB day 6 and combination day 6. Each fold excluded the target distribution and all transitions involving it.

All methods used the same fitting seed and the data retained in each fold. The MultiNeD drift module was trained on the retained single-cell distributions and their temporal transitions. Within each fold, we standardized both training and held-out program scores using the training-cell means and standard deviations. The first and 99th percentiles of the standardized training scores defined the $[0, 1]$ evaluation scale.

OT-CFM[2], MIOFlow[3] and TIGON[4] used cell states, time and binary indicators for anti-PD-1 and anti-4-1BB. TIGON received no ground-truth growth rates. The other comparators were a treatment-specific linear shift, persistence and entropic-OT barycentric transport.

Cellular-state errors were measured using debiased transport cost, energy distance, mean absolute error (MAE) of program means and empirical Wasserstein-1 distance. The transport cost


*Corresponding author: xfzou@whu.edu.cn.

excluded the entropy term used to compute the coupling. Wasserstein-1 used Euclidean distances and exact empirical optimal transport[5]. The six held-out folds served as the evaluation units (Supplementary Table S1).

For the held-out tumor-volume evaluation, measurements on days 4, 10, 14 and 17 were excluded separately for each treatment, together with the corresponding cellular distribution when available. This gave 16 held-out settings and 48 fold evaluations across three seeds. Program-score means, standard deviations and activity-mapping quantiles were fitted to the training cells in each fold. When a cellular distribution was excluded, the drift network was pretrained on the remaining single-cell data; otherwise, the network pretrained on the full single-cell dataset was used. With the drift network fixed, the mechanistic parameters were optimized using the remaining cellular distributions and tumor-volume measurements. For each treatment, MAE was calculated across the four held-out days within each seed and then averaged across seeds (Supplementary Fig. S1b). The six-method full-data evaluation used all cellular observations. Within each run, all methods started from the same control day 1 sample and were evaluated against the 20 subsequent treatment–time distributions. MultiNeD used the drift module pretrained for 800 epochs. We averaged the metrics across three seeds.

Training-objective ablations were evaluated separately on the full dataset, with both the drift network and mechanistic parameters jointly optimized. The full model was compared with the local-only, rollout-only and no-pretraining variants described in the main Methods and with a nearest-neighbor MSE variant (Supplementary Table S2). The full model combined local and rollout losses during drift pretraining. During joint calibration, it compared distributions simulated from control day 1 with later observations. The nearest-neighbor MSE variant used symmetric nearest-neighbor MSE for drift pretraining and optimal transport for joint calibration. Its pretraining rollouts started from control day 1, as in the rollout-only variant.

#### 1.2 Neural drift pretraining and multiscale joint calibration settings

The neural drift network had eight inputs (five program scores, two drug exposures and time), three hidden layers of 256 units with SiLU activations, and five outputs, giving 135,173 trainable parameters. The output layer was initialized to zero. We set $v_{\max} = 10\,\mathrm{day}^{-1}$ and $\tau_v = 15$ days in the drift equation, using the experimental day as $t$ and $t/\tau_v$ as the network time input. Drug decay rates were $k_P = 0.23\,\mathrm{day}^{-1}$ and $k_B = 0.10\,\mathrm{day}^{-1}$. With zero initial exposure and instantaneous dosing, normalized drug exposures followed

$$P(t) = \sum_{k:t_k \leq t} u_{P,k} e^{-k_P(t-t_k)}, \qquad B(t) = \sum_{k:t_k \leq t} u_{B,k} e^{-k_B(t-t_k)}, \tag{1}$$

where $u_{P,k}$ and $u_{B,k}$ are the normalized doses administered at time $t_k$. The experimental schedules used unit anti-PD-1 doses on days 1 and 4 and a unit anti-4-1BB dose on day 2.

The optimal transport coupling[6] used uniform particle weights for drift pretraining and observed cells, and normalized predicted particle weights for joint calibration. It used entropy regularization $\varepsilon = 0.08$ and 60 log-domain Sinkhorn iterations. The transport cost excluded the entropy term, as defined in the main Methods. Drift pretraining used $\lambda_{\text{rollout}} = 0.5$ and $\lambda_{\text{disp}} = 10^{-5}$, with the local-loss coefficient set to one. The network was trained for 800 epochs using AdamW[7], 256 particles per distribution, ten Euler steps per day (0.1 day per step), a learning rate of $10^{-3}$ and weight decay of $10^{-5}$.

Full-data joint calibration used four treatment groups, with $\lambda_C = 2$ and $\epsilon_C = 10^{-8}$ in the tumor-volume loss. The multiscale objective was $\mathcal{L}_{\text{joint}} = \mathcal{L}_z + 2\mathcal{L}_C$, combining the cellular optimal-transport loss with the tumor-volume fitting loss. Training used 600 epochs, 512 initial equal-weight particles and an integration step of 0.1 day for the coupled model. AdamW learning rates were $10^{-3}$ for the drift network and $10^{-2}$ for the mechanistic parameters, with weight decay of $10^{-5}$. The learning rate was halved after 30 epochs without improvement, with a minimum of $10^{-7}$.

For tumor-volume holdout evaluation, the drift network was pretrained for 200 epochs using 256 particles when the corresponding cellular distribution was excluded. Otherwise, the network pretrained on the full single-cell dataset was used. With the drift network fixed, the mechanistic parameters were optimized using the remaining cellular distributions and tumor-volume measurements.

#### 1.3 Activity mapping, mechanistic parameters and numerical settings

The activity coefficients were fixed at $\mathbf{w} = (0.2, 0.6, 0.8, 1.0, 0.4)^{\mathsf{T}}$, corresponding to precursor, activation, early effector, cytotoxic and dysfunction, respectively. The lower and upper reference values $\ell_j$ and $h_j$ were set to the first and 99th percentiles of each program score, with $\epsilon_r = 10^{-8}$. Activity was calculated for each particle and averaged with its normalized weight. The cytotoxic program served as the reference for the fixed activity coefficients. The dysfunction score includes checkpoint genes such as *Pdcd1* and *Tigit*, alongside *Klrk1* and *Hcst*, which encode the costimulatory receptor NKG2D and its signaling adaptor DAP10[8]. This gene composition and the direct tumor-cell killing observed in terminally exhausted $CD8^+$ T cells from B16-OVA tumors[9] motivated a smaller positive weight for the dysfunction program.

Calibration started at $t_0 = 1$ day with $N(t_0) = 1$. The killing coefficient $\eta$ and influx rate $\sigma$ were fitted on this normalized abundance scale. Fixed parameters were $d_N = 0.18\,\mathrm{day}^{-1}$ and $K_P = K_B = 0.5$. Parameter bounds were $r_C \in [0.005, 2]$, $K \in [2000, 6000]$, $\eta \in [0.01, 0.3]$, $\sigma \in [0, 0.8]$, $\lambda \in [0, 15]$, $K_S \in [30, 500]$ and $f_B, g_B, g_P \in [0, 15]$. The rates $r_C$, $\eta$, $\sigma$, $\lambda$ and $d_N$ have units $\mathrm{day}^{-1}$. The volumes $K$ and $K_S$ have units $\mathrm{mm}^3$. The coefficients $f_B$, $g_B$, $g_P$ and exposure scales $K_P$, $K_B$ are dimensionless. Positive parameters were represented using softplus or exponential transformations, with bounds enforced during optimization.

The incoming-state distribution $q_{\mathrm{in}}$ was constructed from control day 1. Candidate cells were sampled without replacement, with a maximum of 2,048 cells and quotas balanced across mice subject to available cell counts. Because this group contained 1,595 cells, all were included. States at or above the pooled 70th percentile of precursor scores ($z_{\mathrm{precursor}} = -0.09926$) were retained, yielding 479 states; their empirical frequencies defined $q_{\mathrm{in}}$. At each integration step, one state was sampled with replacement from $q_{\mathrm{in}}$ and assigned the incoming mass $h\sigma F(B)$. Transported old particles retained their relative weights and shared the reaction-updated old mass. The combined masses were normalized to obtain the next distribution. Tumor volume was updated using the activity of transported old particles before influx, with a lower bound of $C_{\min} = 10^{-3}\,\mathrm{mm}^3$. Gradients propagated through particle states and masses conditional on the sampled inflow states.

#### 1.4 $CD8^+$ T cell functional-state velocity visualization and predicted distributions

A common diffusion-map embedding[10] was constructed from 10,158 observed five-dimensional cellular states. We sampled up to 512 cells without replacement from each treatment–time group. Standardized program scores were used to build a Gaussian affinity graph with 64 nearest neighbors. The bandwidth was set to the median squared distance to the 64th neighbor. The graph was symmetrized using the maximum affinity and normalized for sampling density with exponent one. Three nonconstant diffusion coordinates were weighted by their eigenvalues, oriented using program-score correlations and scaled to unit standard deviation. Simulated states were projected using Nyström extension.

For the trajectories in main Fig. 3a, we simulated days 1–6 using three seeds and 256 initial particles per treatment. States were recorded every 0.5 day. Initial and incoming particles were assigned by index to 18 groups per treatment and simulation, with each particle retaining its assignment over time. At each observation time, we calculated pseudocell coordinates as weighted means of the projected particle coordinates within each group. Treatment-specific ellipses were constructed using robust Mahalanobis-distance contours and expanded to include the group centers.

For the functional-state velocity visualization in main Fig. 3b, the projection step was $\Delta t_{\text{proj}} = 0.01$ day. Projected functional-state velocities were averaged with particle weights within each group and then pooled across days 1–5.5 on a $7 \times 7$ grid. The resulting field was interpolated to a $56 \times 56$ grid, restricted to regions with data and smoothed using a Gaussian filter. The streamlines represent the projected functional-state velocity field, while simulated trajectories also include the weighted inflow update. The same velocity fields were displayed against precursor, activation, early-effector and dysfunction scores in Supplementary Fig. S2a–d. For each program, color limits were based on the pooled second and 98th percentiles across treatments and centered at zero.

The predicted program-score distributions in Supplementary Fig. S3 used 256 initial particles per treatment and retained all weighted particles at 121 time points over days 1–17. For each program, 40 equal-width bins covered the pooled predicted score range with 2% padding and were shared across treatments. At each time point, bin probabilities were calculated by summing normalized particle weights and then standardized by subtracting their mean and dividing by their standard deviation across bins. The values were then smoothed along both score and time using the $[0.25, 0.5, 0.25]$ kernel. The color scale was fixed at $[-2, 2]$, while the vertical axes retained the original standardized program scores.

#### 1.5 Model-based program sensitivities under different treatments

Parameters of the calibrated coupled neural–mechanistic model were kept fixed during the perturbation analysis. On each of days 1–6, one standardized program score was shifted by $\pm\delta$, while the other scores, tumor volume, normalized $CD8^+$ T cell abundance and particle weights remained unchanged at the intervention time. Baseline and perturbed simulations replayed the same saved incoming-particle draws.

CTB was calculated over days 1–17 using trapezoidal integration on a grid of 161 time points. The trajectories before each intervention were unchanged. The tumor-volume integral was normalized by $16C(1)$, using the same initial tumor volume for each matched set of simulations. This normalization cancels in the sensitivity ratio defined in the main Methods.

Reference sensitivity weights were averaged across six intervention days and three simulation seeds using $\delta = 0.5$ standardized units (main Fig. 3c). Standard deviations across the 18 intervention-day and seed combinations are shown in Supplementary Fig. S4a. The analysis was repeated with $\delta = 0.25$ and $\delta = 1$ to assess sensitivity to perturbation magnitude (Supplementary Fig. S4b).

#### 1.6 Mapping SW-CD8 to human cohorts and survival analysis

Mouse program genes were mapped to human orthologs using HCOP[11]. For one-to-many mappings, gene weights were divided among the available human orthologs and renormalized over the mapped genes. Contributions from genes shared across programs were summed. Gene expression and program scores were standardized using the reference samples from each human cohort. The sensitivity-weighted $CD8^+$ T cell score (SW-CD8) was calculated using fixed mouse-derived sensitivity weights, with control weights for TCGA-SKCM and anti-PD-1 weights for the melanoma cohort of Liu et al.[12] and GSE272734. These weights were not fitted to human survival outcomes. The gene coefficient $\beta_g$ denotes the coefficient of standardized gene expression.

TCGA-SKCM[13] expression data were obtained from UCSC Xena[14] as $\log_2(\mathrm{FPKM}+1)$ values. One tumor sample was retained per patient, with 469 samples used for gene and program standardization. Overall-survival analysis included 455 patients (220 deaths), including a metastatic subset of 359 patients (194 deaths). Kaplan–Meier analyses used median score splits without outcome-based threshold selection. The full-cohort median was $-0.018993242$, giving 228 high-score and 227 low-score patients. Univariable Cox models used Efron ties and reported hazard ratios per score standard deviation, with Wald 95% confidence intervals (Supplementary Fig. S4c; Supplementary Table S3).

The anti-PD-1 melanoma cohort included 104 pretreatment tumor RNA-seq samples from Liu et al.[12], selected using biopsy-context code 3. Expression data were obtained from Supplementary Data 2 and clinical information from Supplementary Table 1 of the original study. Expression values were transformed as $\log_2(\mathrm{TPM}+1)$ before gene and program standardization within the cohort. Survival analyses included 73 progression-free-survival events and 52 overall-survival events, using the fixed anti-PD-1 program weights (Supplementary Table S3).

#### 1.7 SW-CD8 comparisons, fixed-gene approximations and functional enrichment

We compared control-weighted SW-CD8 with five Ridge Cox models trained on TCGA-SKCM survival data. These models used five program scores, all mapped genes, or the top 10, 20 and 50 genes ranked by absolute SW-CD8 coefficient. The all-gene model included 226 genes after excluding four with zero expression variance. Ridge models used five outer cross-validation folds and four inner folds for penalty selection, with feature scaling based on training data. The same outer folds were used for all gene-level models.

Harrell's C-index was calculated using negative SW-CD8 and the original out-of-fold Ridge risk predictions. For Cox association analyses, Ridge risk scores were negated so that higher scores indicated better survival, consistent with SW-CD8. Univariable Cox models used Efron ties and reported hazard ratios per score standard deviation, with Wald 95% confidence intervals. Estimates for Ridge models were conditional on the out-of-fold predictions (Supplementary Table S3).

We also evaluated fixed Top10, Top20 and Top50 versions of SW-CD8 by retaining the original coefficients of the highest-ranked genes, without fitting to survival outcomes. Pearson correlations with the full score were calculated using 469 TCGA tumors and 368 metastatic samples. Survival C-indices were evaluated in 455 patients and 359 metastatic patients, respectively, with 95% confidence intervals from 1,000 patient-level bootstrap samples (Supplementary Table S3). These fixed scores were evaluated separately from the Ridge Cox models.

Functional enrichment was performed using one-sided Fisher exact tests with a background of 56,296 genes with variable expression. GO Biological Process 2025[15], Reactome Pathways 2024[16] and MSigDB Hallmark 2020[17] were tested separately. Benjamini–Hochberg correction[18] was applied to all tested terms within each database and gene set. The analysis included all 226 genes with nonzero SW-CD8 coefficients, as well as the 122 positive- and 104 negative-coefficient genes separately (Supplementary Fig. S5a). Eight representative terms were selected for main Fig. 3e, retaining their original adjusted $P$ values. The 50 genes with the largest absolute coefficients and their membership in these eight terms are shown in Supplementary Fig. S5b.

#### 1.8 Longitudinal SW-CD8 changes in patients and simulations

The longitudinal dataset GSE272734[19] included non-naive $CD8^+$ T cells from four treatment-naive patients receiving anti-PD-1, each sampled at baseline and four follow-up visits. Baseline reference means and variances were calculated with equal weighting across patients. For each gene, let $m_i$ and $q_i$ denote the baseline mean expression and mean squared expression for patient $i$. The reference mean and variance were

$$\mu = \frac{1}{4}\sum_{i=1}^{4} m_i, \qquad s^2 = \frac{1}{4}\sum_{i=1}^{4} q_i - \mu^2. \tag{2}$$

Genes with $s \leq 10^{-8}$ were excluded. Program scores were standardized using the same baseline procedure. Per-cell SW-CD8 was calculated using fixed anti-PD-1 sensitivity weights and averaged within each patient and visit. Changes were calculated relative to each patient's baseline, with means and standard errors calculated across the four patients. Individual trajectories are shown in Supplementary Fig. S4d.

For the mouse comparison, SW-CD8 was calculated using the same anti-PD-1 sensitivity weights. Baseline-relative changes in the control group were subtracted from those in the anti-PD-1 group, and the differences were averaged across three simulation seeds. Mouse days 1–8 and the five human visits were separately scaled to $[0, 1]$ for comparison in main Fig. 3h. The human samples were predominantly from peripheral blood, and no untreated longitudinal group was available.

#### 1.9 Virtual cohorts and DiFCoN architecture

Virtual patients were generated using Latin hypercube sampling, with 128 training, 32 validation and 32 test patients. We used one sampling seed per split. Initial tumor burden $C(1)/K$ was sampled uniformly over $[0.3, 0.7]$. Multipliers for initial effective $CD8^+$ T cell abundance, tumor growth, $CD8^+$ T cell-mediated killing, influx and antigen-dependent proliferation were sampled on a logarithmic scale over $[0.3, 2]$, $[0.8, 1.8]$, $[0.12, 1.2]$, $[0.4, 1.3]$ and $[0.3, 1.2]$, respectively. Each virtual patient's initial $CD8^+$ T cell abundance was scaled relative to the calibration baseline of 1. All other calibrated parameters and neural drift weights were kept fixed.

The Differentiable Feedback–Control Network (DiFCoN) used a history length of $H = 5$ observations and contained 59,970 trainable parameters. The temporal branch mapped 16 input features to 64 channels using a $1 \times 1$ convolution, followed by two residual blocks with kernel size 3, SiLU activations and dropout of 0.05. Average pooling over time produced a 64-dimensional history representation. A separate fully connected branch mapped the current 16 features to 64 units. The two outputs were concatenated and passed through a 64-unit hidden layer and a two-output layer for total dose and anti-PD-1 allocation.

The first observation was repeated to initialize the history. The reduced-input network used six features: previous drug doses, absolute and relative tumor burden, remaining budget and time. The schedule-only network used only budget and time. Networks were trained separately for each input configuration. Full-input networks were also retrained with history lengths $H = 3, 4, 5$.

#### 1.10 DiFCoN observation transforms and differentiable model rollouts

The observation map $\mathcal{O}$ defined in the main Methods contained 16 features. Absolute and baseline-relative values were transformed as

$$\phi_{\text{abs}}(x; x_{\text{ref}}) = \frac{\log(1 + x)}{\log(1 + x_{\text{ref}})}, \quad \phi_{\text{rel}}(x; x_0) = \log\left[\max\left(\frac{x}{x_0}, \epsilon_{\text{obs}}\right)\right]. \tag{3}$$

Reference scales were $C_{\mathrm{ref}} = 6000$, $N_{\mathrm{ref}} = 10$ and $a_{\mathrm{ref}} = 2$, with $\epsilon_{\mathrm{obs}} = 10^{-8}$. Patient-specific baseline values were $C_0 = C(t_0)$ and $N_{\mathrm{init}} = N(t_0)$. Drug-exposure inputs were normalized as $P/P_{\mathrm{cap}}$ and $B/B_{\mathrm{cap}}$, with $P_{\mathrm{cap}} = B_{\mathrm{cap}} = 10$. The function $s(\cdot)$ denotes the logistic sigmoid. Dynamics evolve standardized coordinates $z_j$, activity uses quantile-scaled scores $r_j(\mathbf{z})$, and program-score inputs use $s(\overline{z}_j)$, with particle-weighted averaging performed before the sigmoid.

**Input features (16 total).**

| Feature group | Count | Transformation |
| --- | --- | --- |
| Mean program scores | 5 | $s(\overline{z}_j)$, in the fixed five-program order |
| Previous doses | 2 | $u_{P,k-1}, u_{B,k-1}$ |
| Absolute tumor volume | 1 | $\phi_{\mathrm{abs}}(C; C_{\mathrm{ref}})$ |
| Relative tumor volume | 1 | $\phi_{\mathrm{rel}}(C; C_0)$ |
| Normalized $CD8^+$ T cell abundance | 1 | $\phi_{\mathrm{abs}}(N; N_{\mathrm{ref}})$ |
| Relative $CD8^+$ T cell abundance | 1 | $\phi_{\mathrm{rel}}(N; N_{\mathrm{init}})$ |
| Mean $CD8^+$ T cell activity | 1 | $\phi_{\mathrm{abs}}(a; a_{\mathrm{ref}})$ |
| Drug exposures | 2 | $P/P_{\mathrm{cap}}, B/B_{\mathrm{cap}}$ |
| Remaining dose budget | 1 | $b_k/D_{\mathrm{max}}$ |
| Elapsed time | 1 | $(t_k - t_0)/(T - t_0)$ |

The treatment period was $t_0 = 1$ to $T = 17$ days, with 16 daily dosing decisions. The daily total-dose limit was $d_{\mathrm{max}} = 1$, the individual drug limits were $d_P = d_B = 1$, and the total dose budget was $D_{\mathrm{max}} = 3$. The action mapping in the main Methods enforced these constraints, with a final budget adjustment for numerical accuracy. During training, proportional rescaling used tensor operations, so gradients propagated through the adjustment when it was active. All doses were expressed in normalized units.

Drug exposures were initialized at zero. Each dose increased the corresponding exposure immediately, followed by exponential decay between doses:

$$P(t+h) = P(t)e^{-k_P h}, \qquad B(t+h) = B(t)e^{-k_B h}. \tag{4}$$

We simulated the cellular and tumor–immune dynamics using 0.1-day Euler steps and the weighted-particle update. Within each step, the drift and reaction terms used the current drug exposures before the decay update. Training and validation for checkpoint selection started with 48 equal-weight particles per patient. Test evaluation, validation-derived open-loop schedule construction, input attribution and history interventions started with 96. One inflow particle was appended per integration step. During DiFCoN training, loss gradients were backpropagated through these model rollouts, while the calibrated coupled neural–mechanistic model parameters remained fixed.

#### 1.11 Multi-objective loss definitions, weights and optimization

Cumulative tumor burden (CTB) was calculated by trapezoidal integration of relative tumor volume over $[t_0, T]$, as defined in the main Methods. The baseline denominator and integration duration were bounded below by $10^{-8}$ for numerical stability. The functional target used $\rho_a = 0.9$, with the late-activity window set to $\tau_F = 3$ days. Mean activity over this interval was calculated using trapezoidal integration, with $\epsilon_F = 10^{-8}$ in the functional penalty. The smoothness penalty averaged squared dose changes between consecutive decisions across both drugs, as defined in the main Methods.

The efficiency penalty was defined as

$$E = \frac{\beta_T[1 - c(T)] + \beta_A[1 - \mathrm{CTB}]}{D_{\mathrm{tot}} + d_0}, \tag{5}$$

$$\mathcal{L}_E = s\left(-\frac{E}{E_{\mathrm{ref}}}\right), \tag{6}$$

where $E$ measures baseline-relative tumor reduction per unit dose and $s(\cdot)$ is the logistic sigmoid. We set $\beta_T = \beta_A = 1$, $d_0 = 0.1$ and $E_{\mathrm{ref}} = 1$. The offset $d_0$ prevents division by zero when no treatment is administered.

The objective weights were $w_T = w_A = 1$, $w_F = 0.5$, $w_S = 0.02$ and $w_E = 0.1$. The dose penalty used the normalized weight $\widetilde{w}_d$, defined by

$$w_d = \frac{\widetilde{w}_d}{D_{\mathrm{ref}}}, \tag{7}$$

with $D_{\mathrm{ref}} = 3$. The reference strategy used $\widetilde{w}_d = 1$. Dose-weight comparisons used $\widetilde{w}_d \in \{0, 0.1, 0.3, 0.5, 0.75, 1, 1.5, 2\}$, with the seven positive values displayed in main Fig. 5a.

DiFCoN was trained for 200 epochs using AdamW, with batch size eight, learning rate $2 \times 10^{-4}$, weight decay $10^{-5}$ and gradient clipping at one. Validation was performed every five epochs, and the network parameters yielding the lowest validation loss were selected. The learning rate was halved after four validation evaluations without improvement, with a minimum of $10^{-6}$. Main Fig. 4 shows the results of one training run. The dose-weight sweep used three training seeds per weight. Training curves and additional strategy outcomes are shown in Supplementary Fig. S6a–d, while objective ablations and input comparisons are reported in Supplementary Table S4.

#### 1.12 DiFCoN benchmarking, objective ablation and history analysis

For the feedback comparison, a fixed open-loop schedule was constructed by averaging the daily actions of the trained strategy network across validation patients. A separate schedule was obtained for each of three training runs and applied to the same 32 test patients. Mean drug allocations and standard deviations across runs are shown in Supplementary Fig. S7b. Relative tumor trajectories were averaged across runs within each patient, then summarized as means and standard errors across patients (Supplementary Fig. S7a).

The ten-strategy benchmark used the same 32 test patients and three random seeds. The strategies included no treatment, fixed anti-PD-1, fixed anti-4-1BB, fixed combination treatment, validation-derived open loop, DiFCoN, patient-specific gradient optimization, model predictive control (MPC)[20], diagonal CMA-ES[21] and soft actor–critic (SAC)[22]. All methods were evaluated using the same treatment objective and dose constraints.

Patient-specific gradient optimization used 300 iterations with a learning rate of 0.02. MPC optimized five future dosing decisions using 60 iterations per decision and the same learning rate. Previously delivered doses were fixed, and doses beyond the active window were set to zero. Each candidate was simulated to the final treatment time and evaluated using the full treatment objective; only the first optimized action was implemented before reoptimization. Both methods used gradient clipping at five and initial doses of 0.0625 per drug. Diagonal CMA-ES used 24 candidates per generation, 80 generations and an initial scale of one. SAC used two hidden layers of 128 units, 3,000 training episodes, batch size 128, learning rate $3 \times 10^{-4}$, discount factor 0.99, target-update coefficient 0.005 and automatic entropy tuning with an initial coefficient of 0.2 and a target entropy of $-2$. The terminal reward was based on the common treatment objective, with discounting and entropy regularization used during SAC training.

For the ten-strategy benchmark, outcomes were averaged across seeds within each patient before statistical testing. Two-sided paired $t$ tests compared the nine alternative strategies with DiFCoN across four endpoints, with Holm correction[23] for 36 comparisons. The 95% confidence intervals in main Fig. 6a were calculated using Student's $t$ distribution across 32 patients. Seed stability was assessed using the mean and standard deviation of the 32-patient cohort means across three runs (Supplementary Fig. S7c). The benchmark varied evaluation simulation seeds across training runs, whereas the feedback comparison used a common evaluation seed base. Online evaluation time was measured in seconds per patient using GPU execution and included simulation and patient-specific optimization, but excluded offline training.

Objective ablations separately set $w_T = 0$, $w_A = 0$, $w_F = 0$ or $w_E = 0$, with the network retrained under otherwise unchanged settings. Objective ablations were evaluated using one training run, while observation-input and history-length comparisons used three independent training runs. Results were summarized across the same 32 test patients, with means and standard deviations across runs where applicable (Supplementary Table S4). Networks with history lengths $H = 3, 4, 5$ were trained separately. The historical-input interventions in main Fig. 5g varied the observations with the parameters of each of the three trained networks held fixed.

Temporal attribution was evaluated across three training seeds on 32 validation patients using 96 particles, with network parameters fixed. Integrated gradients[24] were calculated for the total-dose and anti-PD-1-allocation logits using 32 interpolation points between a zero-input history and the observed history. Absolute attributions were averaged across patients, decision times and training runs. Contributions from different time steps were normalized separately for each output to calculate the relative importance of current and past observations (main Fig. 5f). Feature-level contributions were summarized separately for the current observation and the four preceding observations, without further normalization (Supplementary Fig. S6e).

For the historical-input interventions, the current-only setting repeated the current observation across all five history steps. The reversed-history setting reversed the four preceding observations while preserving the current observation. Both interventions used the original trained networks without retraining. We used the same 32 validation patients as in the attribution analysis. Differences were evaluated across patients using two-sided Wilcoxon signed-rank tests, with bootstrap confidence intervals for mean differences.

### 2 Supplementary Results

#### 2.1 Leave-one-time-point-out evaluation and training ablations

Tumor-volume errors in the held-out evaluation varied across treatments and time points, with larger errors in the control group at later times (Supplementary Fig. S1b). The full-data training ablations showed different results for cellular dynamics and tumor-volume fitting. Compared with the full model, local-only training reduced fitted tumor-volume MAE from 20.53 to 12.48 $mm^3$, and rollout transport cost increased from 0.586 to 1.975. The nearest-neighbor MSE variant gave a rollout cost of 0.597 (Supplementary Table S2). The ablation metrics were computed on the training data.

#### 2.2 Projected functional-state velocity and predicted program distributions

The projected functional-state velocity field was also displayed against precursor, activation, early-effector and dysfunction scores (Supplementary Fig. S2a–d). These panels use the same projected velocities as main Fig. 3b, with different program scores shown as background colors. Compared with control, combination treatment occupied regions with higher activation and early-effector scores and lower precursor scores.

The predicted distributions in Supplementary Fig. S3 show changes in all five program scores over days 1–17 under the four experimental treatment schedules. These distributions provide information about the variation in cellular states over time beyond the mean program scores reported in the main text.

#### 2.3 Program sensitivities across treatments and perturbation magnitudes

The sensitivity weights in main Fig. 3c are shown with standard deviations across intervention days and simulation seeds in Supplementary Fig. S4a. Across all four treatments and three perturbation magnitudes, mean cytotoxic weights remained positive, while mean dysfunction weights remained negative. Early-effector weights changed sign with perturbation magnitude under control and anti-PD-1 treatment (Supplementary Fig. S4b).

#### 2.4 Human outcome associations, score comparisons and functional annotation

In the TCGA-SKCM metastatic subset, control-weighted SW-CD8 separated 359 patients into high- and low-score groups (180 and 179 patients, respectively), with a two-sided log-rank $P = 1.53 \times 10^{-5}$ (Supplementary Fig. S4c). Continuous-score Cox estimates for both TCGA-SKCM and the anti-PD-1 melanoma cohort, together with comparisons against five Ridge Cox models trained on survival outcomes, are reported in Supplementary Table S3.

Individual baseline-relative SW-CD8 trajectories from four patients receiving anti-PD-1 are shown in Supplementary Fig. S4d. Although the mean score increased at later follow-up visits, the magnitude of change differed among patients.

In both the full and metastatic TCGA-SKCM cohorts, fixed SW-CD8 showed survival discrimination similar to the five-program Ridge Cox model but lower than the all-mapped-gene Ridge Cox model. The fixed Top50 approximation retained C-indices of 0.627 and 0.615, respectively, with Pearson correlations of 0.997 with the full SW-CD8 in both cohorts (Supplementary Table S3). Functional enrichment of the complete gene set and the positive- and negative-coefficient groups is shown in Supplementary Fig. S5a. The annotations of the 50 genes with the largest absolute coefficients are shown in Supplementary Fig. S5b.

#### 2.5 Strategy training, objective ablations and input comparisons

Training and validation losses decreased and stabilized during optimization (Supplementary Fig. S6a,b). Compared with fixed combination treatment, the learned strategy produced similar final cytotoxic scores but lower dysfunction scores (Supplementary Fig. S6c). Patient-level outcomes across three training runs are shown in Supplementary Fig. S6d.

Objective ablations showed that removing the terminal tumor-burden term resulted in almost no dosing and a mean final relative tumor burden of 1.766. Removing the functional term increased the late-activity penalty, while removing the CTB term increased cumulative tumor burden. Removing the efficiency term yielded a similar total dose (Supplementary Table S4). These results were obtained from a single training run.

The reduced-input and schedule-only strategies had lower mean final tumor burdens and used more drug than the full-input strategy. Retraining with history lengths $H = 3, 4, 5$ also produced differences in treatment outcomes (Supplementary Table S4). Feature-level attribution showed contributions from both current and past observations to the total-dose and anti-PD-1-allocation outputs (Supplementary Fig. S6e).

#### 2.6 Open-loop dosing and variation across runs

The relative tumor trajectories under DiFCoN, validation-derived open-loop dosing and fixed combination treatment are shown in Supplementary Fig. S7a. The corresponding open-loop schedules, obtained by averaging daily doses across validation patients, are shown in Supplementary Fig. S7b. These results provide additional details for the feedback comparison in main Fig. 5c,d.

The variation in objective, final relative tumor burden, CTB and total dose across three runs is shown for DiFCoN, CMA-ES, SAC and validation-derived open-loop dosing in Supplementary Fig. S7c. Mean outcomes for all ten strategies are reported in Supplementary Table S5.

### Supplementary Figures

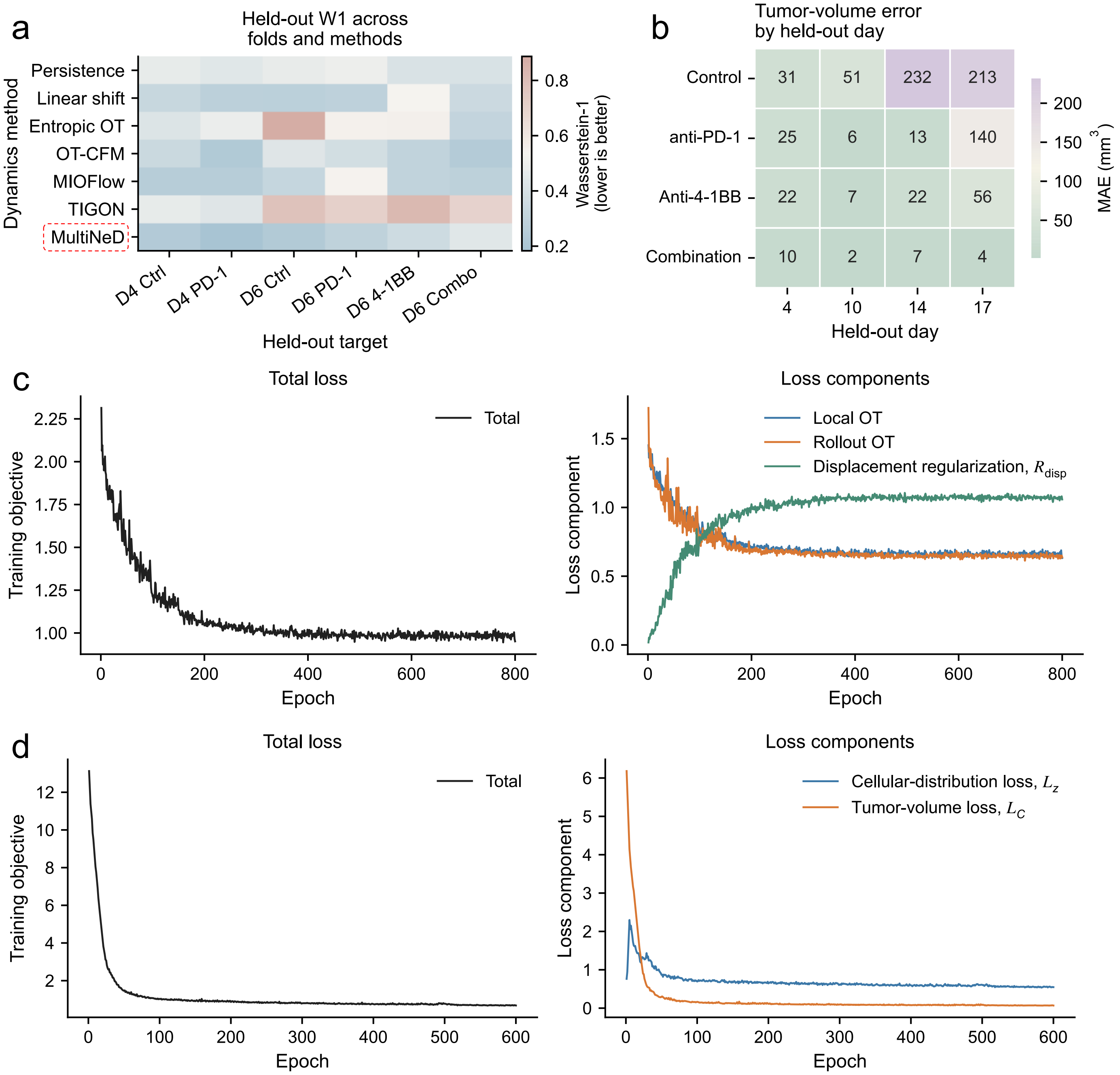



**Fig. S1. Model evaluation and training**
**a,** Empirical Wasserstein-1 distances for seven cellular-dynamics methods across six held-out treatment–time distributions. Each cell shows a Wasserstein-1 distance from one fitting seed. Distances are calculated using Euclidean costs in training-fold normalized coordinates. **b,** Absolute differences between model estimates and observed mean tumor volumes in the leave-one-time-point-out evaluation on days 4, 10, 14 and 17. Values are averaged across three fitting seeds. **c,** Neural drift pretraining losses over 800 epochs. Left, total training loss; right, individual loss components. Curves show one training run without smoothing. **d,** Joint calibration losses over 600 epochs. Left, total loss combining cellular-distribution matching and tumor-volume fitting; right, individual loss components. The tumor-volume loss equals one minus the mean treatment-specific reconstruction $R^2$. Curves show one training run without smoothing.

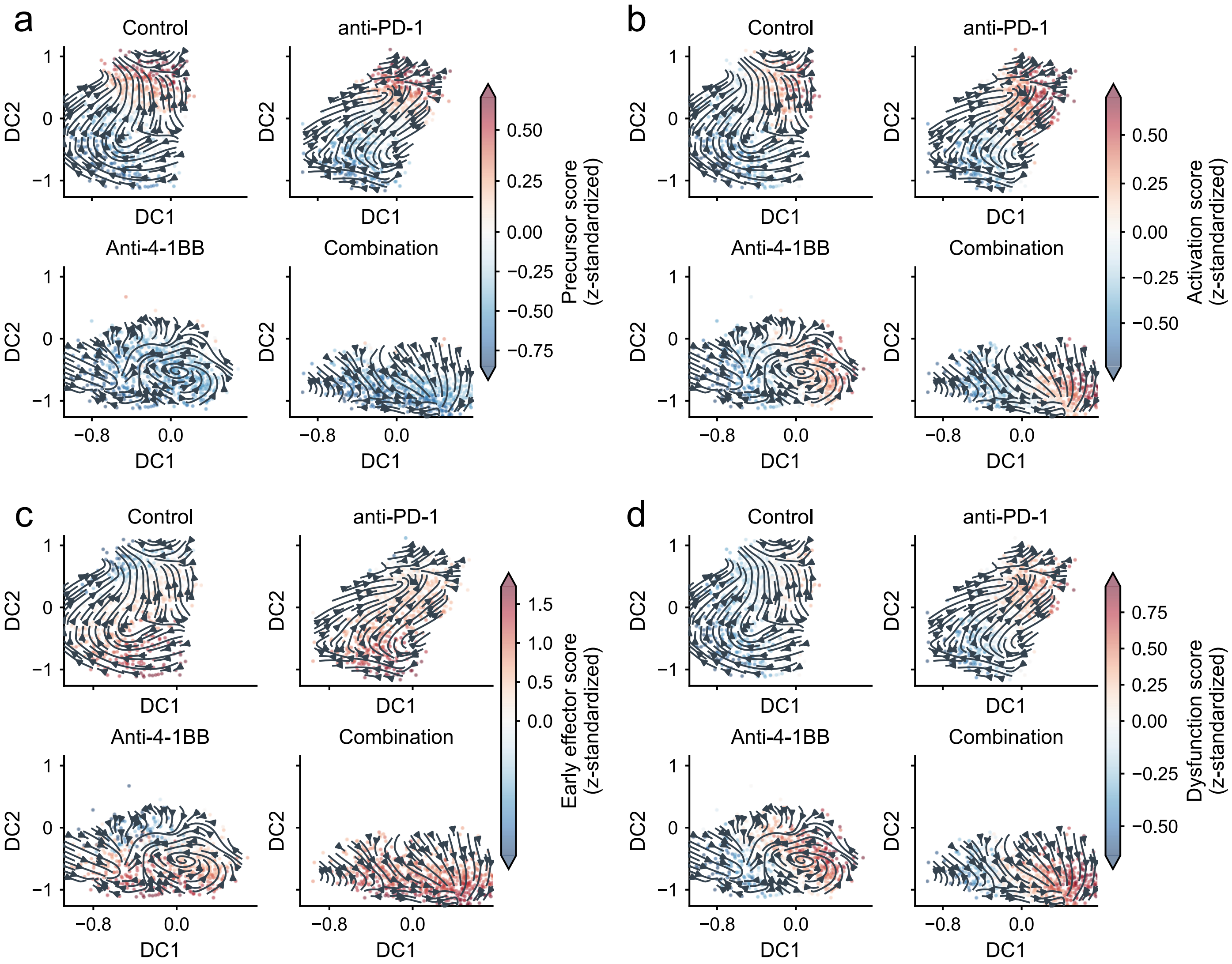


**Fig. S2. Treatment-conditioned projected program dynamics**
Streamlines show the projection of the learned neural drift evaluated along simulated trajectories under four treatments. Background colors show precursor (**a**), activation (**b**), early-effector (**c**) and dysfunction (**d**) program scores. Background states were taken from simulated cells on days 1–6, and projected velocities were summarized over days 1–5.5. For each program, the color scale is shared across treatments and centered at zero, with limits set by the pooled second and 98th percentiles. The corresponding cytotoxic view is shown in main Fig. 3b.

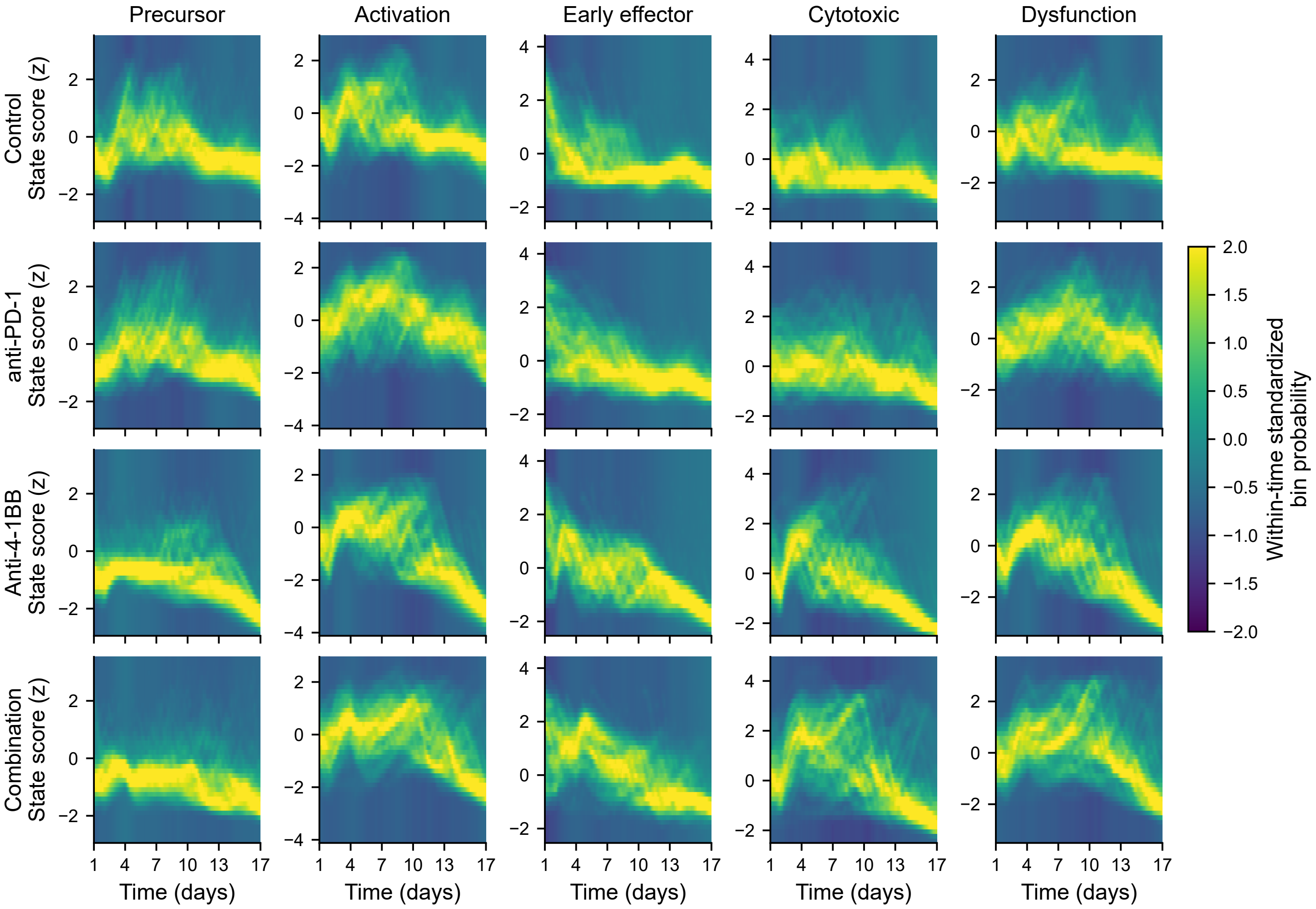


**Fig. S3. Model-predicted program-score distributions**
Predicted distributions of five program scores over days 1–17 under four experimental treatment schedules. Rows indicate treatments and columns indicate programs. Simulations start with 256 particles per treatment and use weighted distributions of 256–496 particles at 121 time points. The 40 score bins for each program are shared across treatments. Colors represent bin probabilities standardized within each time point and smoothed across score and time, with a common color scale from $-2$ to 2. Vertical axes show standardized program scores.

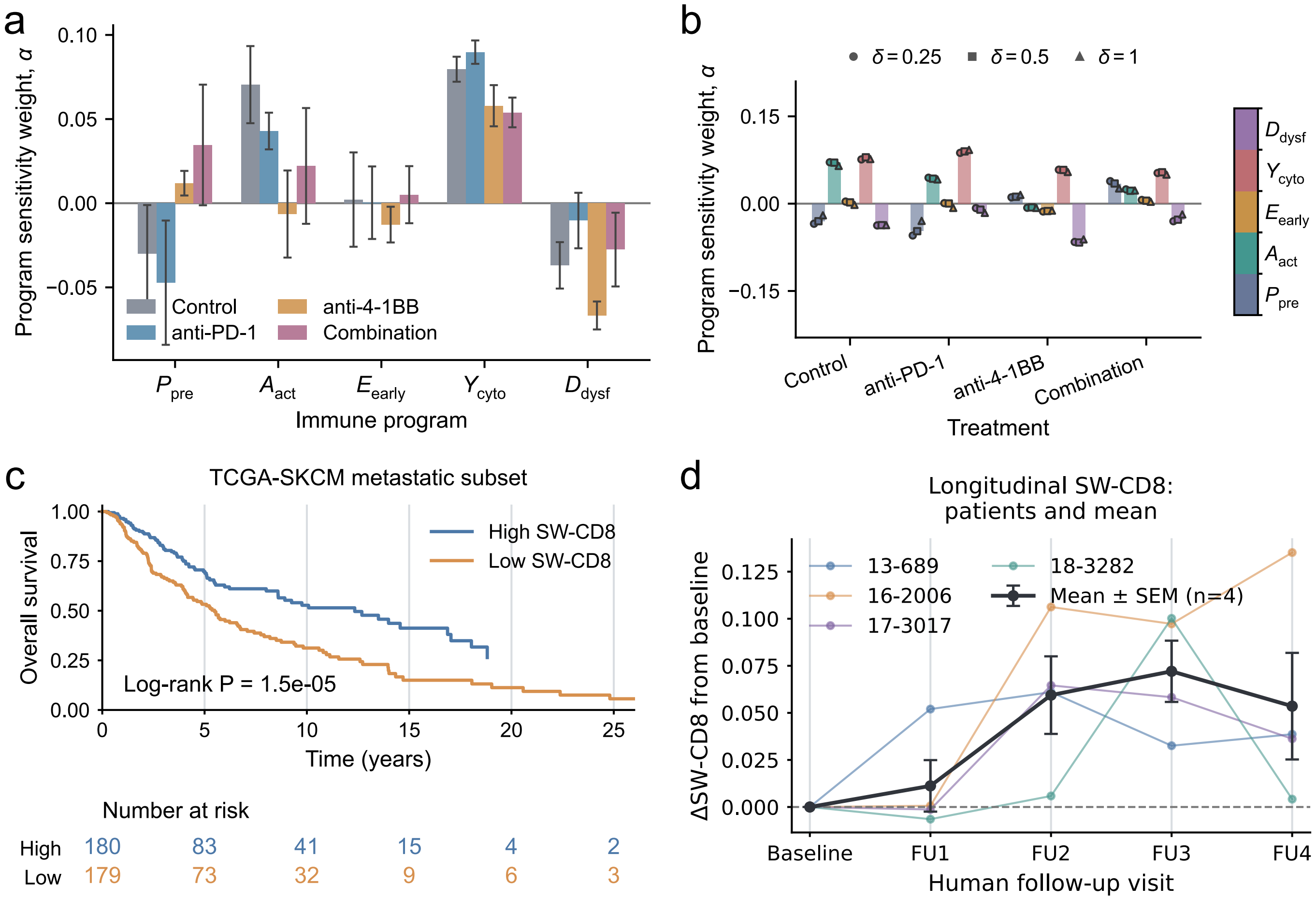


**Fig. S4. Program sensitivities and human SW-CD8 analyses**
**a,** Treatment-specific program sensitivity weights calculated using perturbations of $\delta = 0.5$ standardized units. Bars show mean weights, and error bars indicate standard deviations across six intervention days and three simulation seeds. The mean weights correspond to main Fig. 3c. **b,** Program sensitivity weights under perturbation magnitudes of $\delta = 0.25$, 0.5 and 1. Colors indicate programs, while circles, squares and triangles represent the three perturbation magnitudes, respectively. Each point shows the mean across six intervention days and three simulation seeds; bars indicate the reference weights at $\delta = 0.5$. **c,** Kaplan–Meier overall-survival curves for the metastatic TCGA-SKCM subset stratified by median control-weighted SW-CD8 (high, $n = 180$; low, $n = 179$); two-sided log-rank test ($P = 1.53 \times 10^{-5}$). Numbers below the curves indicate patients at risk. **d,** Baseline-relative SW-CD8 changes in four patients receiving anti-PD-1 treatment, measured at baseline and four follow-up visits. Colored lines show individual patient trajectories; the black line and error bars indicate the mean ± s.e.m. across four patients. The dashed line indicates no change from baseline.

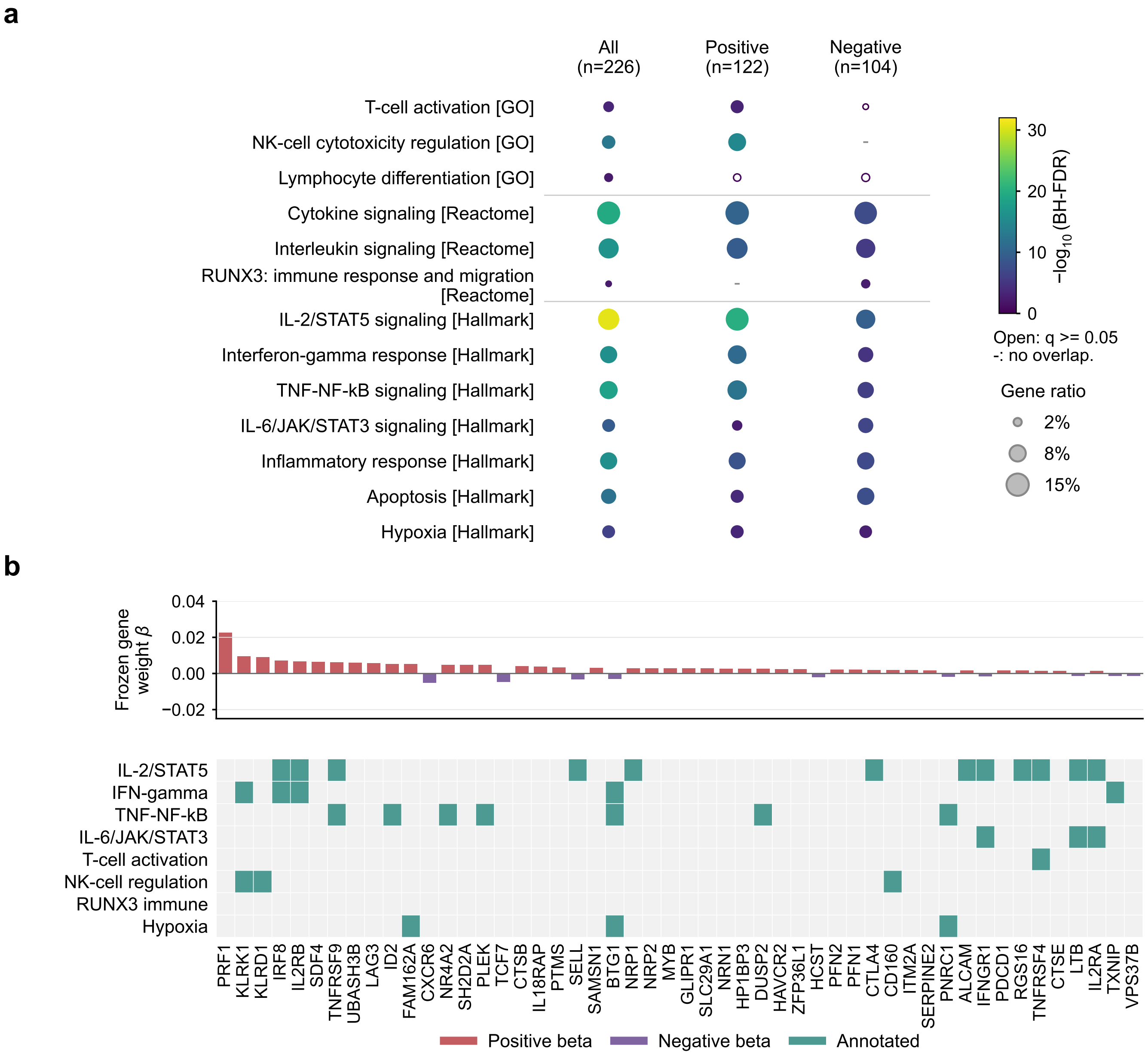


**Fig. S5. Functional composition of SW-CD8**
**a,** Functional enrichment of all 226 genes contributing to control-weighted SW-CD8, including 122 positive- and 104 negative-coefficient genes. Selected GO, Reactome and Hallmark terms are shown. One-sided Fisher exact tests used a background of 56,296 genes, with Benjamini–Hochberg correction. Bubble size indicates gene ratio, and color represents $-\log_{10}$ of the adjusted $P$ value. Open circles indicate adjusted $P \geq 0.05$; dashes indicate no overlap. **b,** The 50 genes with the largest absolute coefficients in control-weighted SW-CD8, ordered by absolute coefficient magnitude. Top, signed gene coefficients; bottom, membership in the eight functional terms shown in main Fig. 3e. The corresponding program contributions for selected genes are shown in main Fig. 3d.

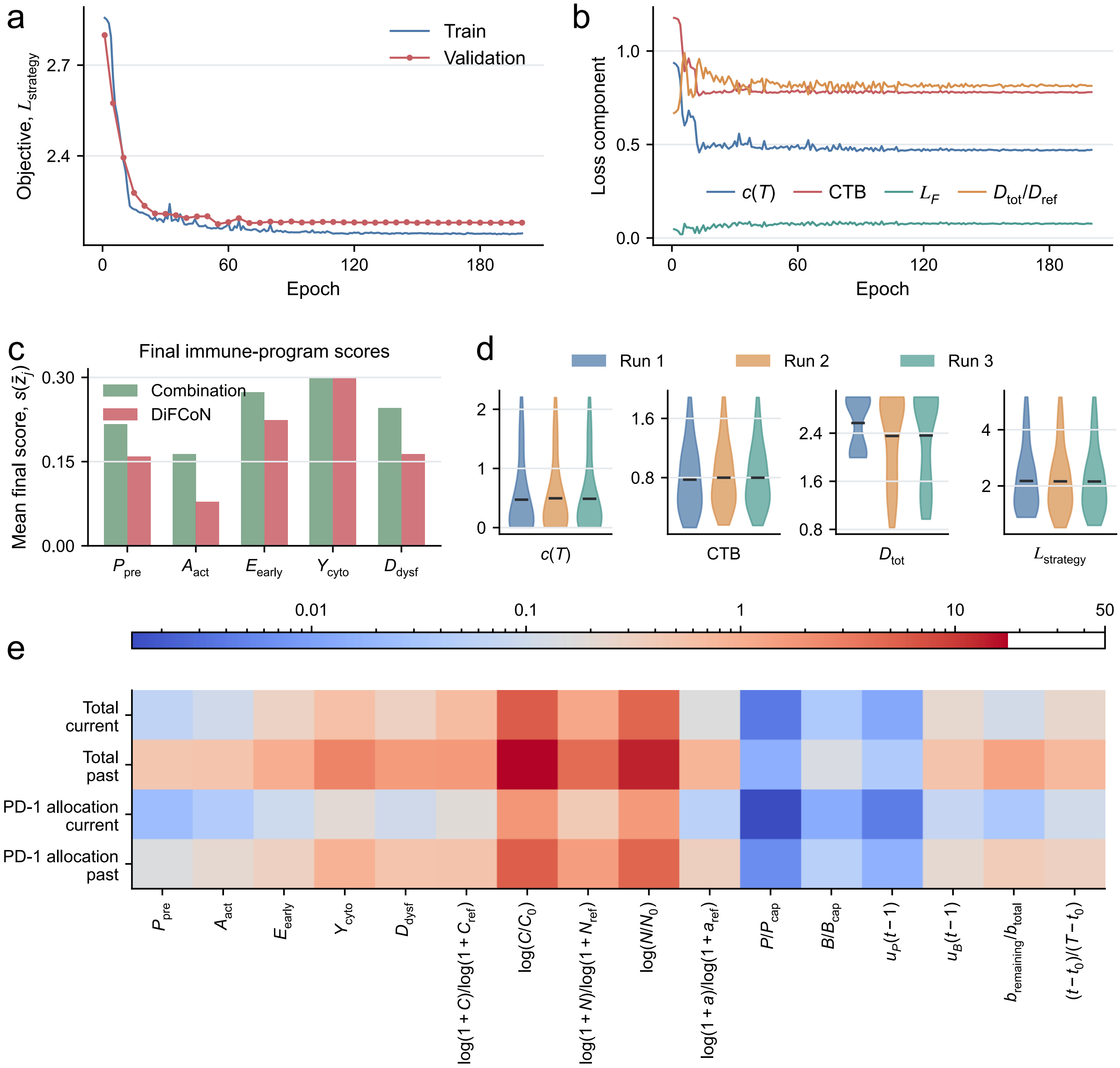



**Fig. S6. Strategy network training, outcomes and input attribution**

**a,** Training and validation losses over 200 epochs for a representative strategy network. Curves show the total objective, with validation at epoch 1 and every five epochs. **b,** Training loss components from the same run: final relative tumor burden $c(T)$, cumulative tumor burden (CTB), functional penalty $\mathcal{L}_F$ and normalized total dose $D_{\text{tot}}/D_{\text{ref}}$, with $D_{\text{ref}} = 3$. Values are shown before objective weighting. **c,** Final program scores under fixed combination treatment and DiFCoN. Scores were calculated by applying the sigmoid function to each patient's mean particle coordinates. Bars show means across 32 test virtual patients from a single training run. **d,** Final relative tumor burden, CTB, total dose and strategy loss across three independent training runs using the reference dose weight. Each violin shows the distribution across 32 test virtual patients, with horizontal bars indicating means. **e,** Mean absolute integrated-gradient attributions of 16 input features to the total-dose and anti-PD-1-allocation logits. Rows distinguish current observations (lag 0) from the four preceding observations (lags $-4$ to $-1$). Attributions are averaged across validation patients, decision times and training runs. Colors indicate absolute attribution values on a logarithmic scale, without normalization.

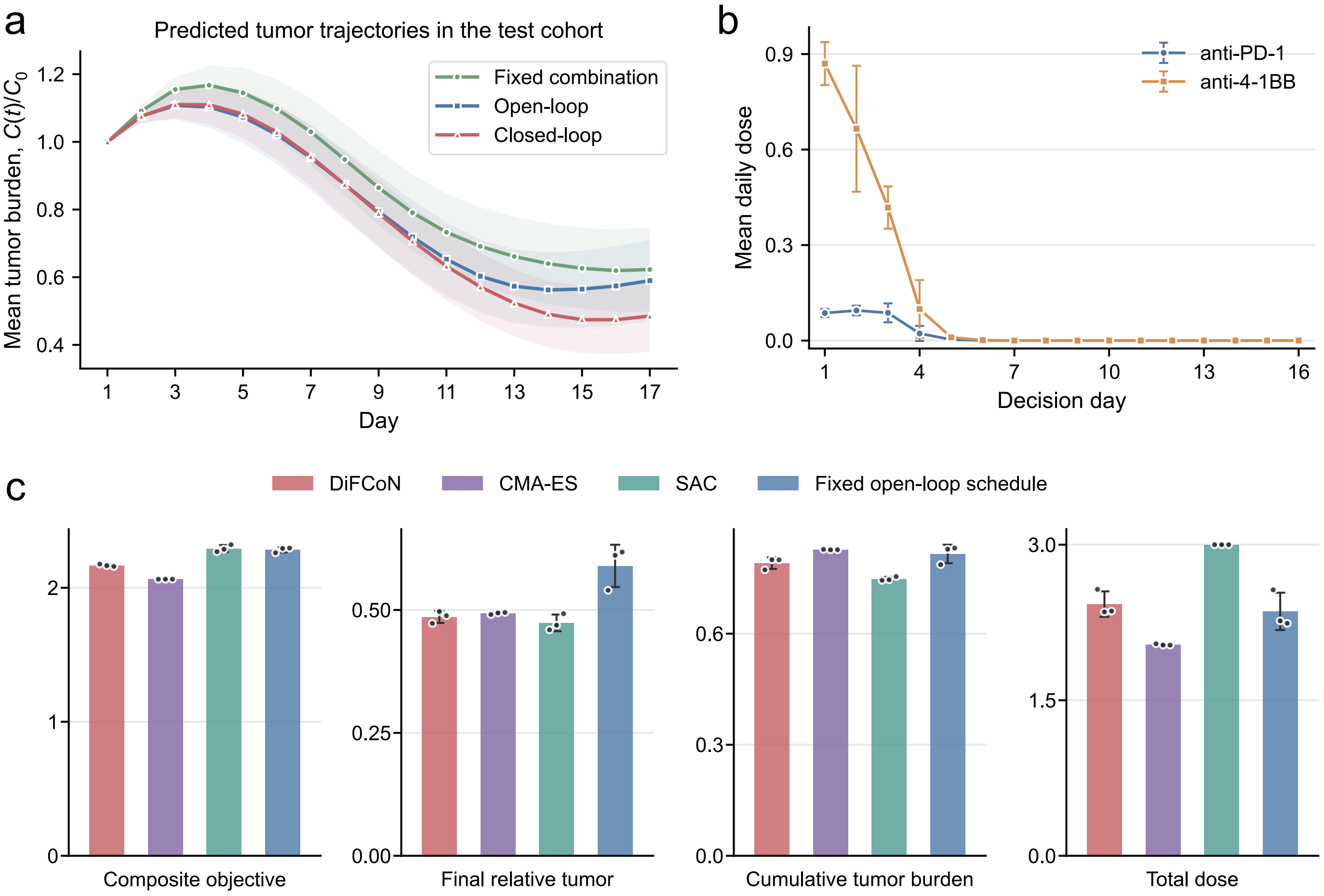



**Fig. S7. Open-loop dosing and variation across runs**
**a,** Relative tumor-volume trajectories under DiFCoN, validation-derived open-loop dosing and fixed combination treatment. Lines and shaded regions show mean ± s.e.m. across 32 test virtual patients after averaging three runs within each patient. **b,** Daily anti-PD-1 and anti-4-1BB doses for the validation-derived open-loop strategy. Each schedule was obtained by averaging the learned doses across validation patients and was fixed during test evaluation. Curves and error bars show mean ± s.d. across three runs. **c,** Strategy objective, final relative tumor burden, cumulative tumor burden (CTB) and total dose for DiFCoN, diagonal CMA-ES, SAC and validation-derived open-loop dosing. Each point represents the mean across 32 test virtual patients from one run. Bars and error bars indicate mean ± s.d. across three runs. Mean outcomes for all ten strategies are reported in Supplementary Table S5.

### Supplementary Tables

Supplementary Tables S1–S6 provide detailed model evaluation results, strategy comparisons and fitted parameters.

**Table S1. Cellular-state evaluation**

##### Leave-one-time-point-out evaluation.

Mean errors across six held-out treatment–time distributions evaluated with one fitting seed. Transport denotes debiased transport cost, Energy denotes energy distance, Mean MAE denotes program-mean absolute error, and $W_1$ denotes empirical Wasserstein-1 distance. Lower values indicate better prediction accuracy.

| Method | Transport | Energy | Mean MAE | $W_1$ |
| --- | ---: | ---: | ---: | ---: |
| MultiNeD drift module | 0.0872 | 0.0983 | 0.0811 | 0.2894 |
| OT-CFM | 0.1101 | 0.1162 | 0.1048 | 0.3198 |
| Conditional MIOFlow | 0.1161 | 0.1336 | 0.0927 | 0.3252 |
| Linear shift | 0.1221 | 0.1187 | 0.1002 | 0.3399 |
| Persistence | 0.2161 | 0.2548 | 0.1591 | 0.4485 |
| Entropic OT | 0.3449 | 0.3981 | 0.1873 | 0.5352 |
| Conditional TIGON | 0.4594 | 0.5176 | 0.2164 | 0.6523 |

##### Table S1 | Full-data cellular-state evaluation before and after multiscale calibration (continued)

The Pretrained model refers to the neural drift network trained using single-cell distributions and treatment schedules, without tumor-volume fitting. MultiNeD refers to the complete coupled model after joint calibration using both single-cell distributions and tumor-volume measurements. Values are averaged over time points within each treatment group using one evaluation seed. Overall values are equally averaged across the four treatment groups. Transport denotes debiased transport cost, Energy denotes energy distance, Mean MAE denotes program-mean absolute error, and $W_1$ denotes empirical Wasserstein-1 distance. Lower values indicate closer agreement.

| Treatment | Model | Transport | Energy | Mean MAE | $W_1$ |
| --- | --- | ---: | ---: | ---: | ---: |
| Control | Pretrained model | 0.0350 | 0.0328 | 0.0444 | 0.1948 |
| | MultiNeD | 0.0204 | 0.0187 | 0.0306 | 0.1698 |
| Anti-PD-1 | Pretrained model | 0.0202 | 0.0127 | 0.0221 | 0.1720 |
| | MultiNeD | 0.0148 | 0.0083 | 0.0195 | 0.1617 |
| Anti-4-1BB | Pretrained model | 0.0119 | 0.0090 | 0.0163 | 0.1511 |
| | MultiNeD | 0.0130 | 0.0082 | 0.0171 | 0.1581 |
| Combination | Pretrained model | 0.0079 | 0.0049 | 0.0114 | 0.1395 |
| | MultiNeD | 0.0165 | 0.0109 | 0.0321 | 0.1676 |
| **Overall** | Pretrained model | 0.0188 | 0.0148 | 0.0235 | 0.1644 |
| | **MultiNeD** | **0.0162** | **0.0115** | **0.0248** | **0.1643** |

#### Table S2. Full-data evaluation and training ablations

Mean results across three training runs using all available observations. One-step and Rollout denote transport costs for one-step cellular-state prediction and multi-step distribution prediction, respectively. Local only used local losses in both drift pretraining and joint calibration. Rollout only used rollouts anchored at control day 1 during pretraining and joint calibration. No pretraining started joint calibration from random drift weights; nearest-neighbor MSE changed the pretraining distribution loss. Volume MAE denotes tumor-volume fitting error in $mm^3$. Lower values indicate lower errors.

| Variant | One-step | Rollout | Volume MAE |
|---|---:|---:|---:|
| Full | 0.6734 | 0.5856 | 20.527 |
| Local only | 0.8680 | 1.9745 | 12.483 |
| Rollout only | 0.9599 | 0.7411 | 21.016 |
| No pretraining | 1.0175 | 0.7851 | 19.351 |
| Nearest-neighbor MSE | 0.7207 | 0.5966 | 19.577 |

The full-data metrics in Supplementary Table S1 were evaluated after reference-quantile scaling to $[0, 1]$. In Supplementary Table S2, both One-step and Rollout use standardized $z$ coordinates and the Sinkhorn settings used for model training. One-step evaluates observed source-to-target transitions, whereas Rollout evaluates trajectories propagated from control day 1; the prediction intervals therefore differ. Errors by held-out day are shown in Supplementary Fig. S1b.

#### Table S3. Human survival associations and fixed-score approximations

##### TCGA-SKCM score comparison

Univariable Cox models report hazard ratios (HRs) per score standard deviation, with Wald 95% confidence intervals and nominal two-sided $P$ values. Fixed-weight SW-CD8 uses fixed mouse-derived program weights from the control condition, while the five Ridge Cox models use out-of-fold predictions from models trained on survival outcomes. For Cox associations, Ridge risk scores were negated so that higher scores indicated better survival. Harrell's C-index was calculated using negative SW-CD8 and the original Ridge risk scores. Cox estimates for Ridge models are conditional on their out-of-fold predictions.

| Predictor | HR (95% CI) | $P$ | C-index |
|---|---|---:|---:|
| *TCGA all: OS, $n = 455$, 220 events* | | | |
| **Fixed-weight SW-CD8** | **0.650 (0.559–0.756)** | $2.20 \times 10^{-8}$ | **0.626** |
| Five-program Ridge Cox | 0.655 (0.561–0.765) | $1.00 \times 10^{-7}$ | 0.623 |
| All-mapped-gene Ridge Cox | 0.601 (0.517–0.699) | $3.69 \times 10^{-11}$ | 0.641 |
| Top10 gene Ridge Cox | 0.651 (0.554–0.764) | $1.50 \times 10^{-7}$ | 0.620 |
| Top20 gene Ridge Cox | 0.681 (0.586–0.791) | $5.20 \times 10^{-7}$ | 0.613 |
| Top50 gene Ridge Cox | 0.697 (0.605–0.803) | $5.56 \times 10^{-7}$ | 0.614 |
| *TCGA metastatic: OS, $n = 359$, 194 events* | | | |
| Fixed-weight SW-CD8 | 0.660 (0.562–0.775) | $4.33 \times 10^{-7}$ | 0.615 |
| Five-program Ridge Cox | 0.668 (0.564–0.790) | $2.57 \times 10^{-6}$ | 0.616 |
| All-mapped-gene Ridge Cox | 0.613 (0.525–0.716) | $5.87 \times 10^{-10}$ | 0.636 |
| Top10 gene Ridge Cox | 0.625 (0.520–0.753) | $6.86 \times 10^{-7}$ | 0.619 |
| Top20 gene Ridge Cox | 0.631 (0.531–0.750) | $1.71 \times 10^{-7}$ | 0.617 |
| Top50 gene Ridge Cox | 0.606 (0.514–0.714) | $2.49 \times 10^{-9}$ | 0.631 |

The all-mapped-gene model included 226 variable genes. TopK Ridge models were trained on survival outcomes, whereas the fixed TopK approximations below retained the original SW-CD8 coefficients.

#### Anti-PD-1 melanoma cohort

Survival associations of anti-PD-1-weighted SW-CD8 in 104 pretreatment melanoma samples from Liu et al.[12]. HRs are reported per score standard deviation, with Wald 95% confidence intervals and nominal two-sided $P$ values.

| Endpoint | $n$/events | HR (95% CI) | $P$ |
| --- | ---: | --- | ---: |
| PFS | 104/73 | 0.802 (0.634–1.013) | 0.0643 |
| OS | 104/52 | 0.835 (0.632–1.102) | 0.202 |

#### Table S3 | Fixed-score approximations (continued)

Fixed Top10, Top20 and Top50 scores retained the original SW-CD8 coefficients of genes ranked by absolute coefficient magnitude, without fitting to survival outcomes. Pearson correlations with the full score were calculated using 469 TCGA tumors and 368 metastatic samples. C-indices were calculated using 455 and 359 patients with survival data, respectively. The 95% confidence intervals were obtained from 1,000 patient-level bootstrap samples.

| Score | Pearson $r$ with full SW-CD8 | C-index (95% CI) |
| --- | ---: | --- |
| *TCGA all* | | |
| Full SW-CD8 | 1.000 | 0.626 (0.579–0.667) |
| Top10 fixed | 0.976 | 0.624 (0.576–0.664) |
| Top20 fixed | 0.987 | 0.627 (0.582–0.667) |
| Top50 fixed | 0.997 | 0.627 (0.579–0.668) |
| *TCGA metastatic* | | |
| Full SW-CD8 | 1.000 | 0.615 (0.572–0.659) |
| Top10 fixed | 0.975 | 0.611 (0.566–0.657) |
| Top20 fixed | 0.988 | 0.616 (0.570–0.660) |
| Top50 fixed | 0.997 | 0.615 (0.572–0.660) |

Longitudinal SW-CD8 trajectories and functional annotations are shown in Supplementary Fig. S4d and Supplementary Fig. S5, respectively.

#### Table S4. Dosing objective ablations and input comparisons

Objective ablations report means across 32 test virtual patients from one training run. Observation and history-length comparisons report means (s.d.) across three independent training runs, each evaluated on the same 32 test patients. Here $c(T)$ is final relative tumor burden, CTB is cumulative tumor burden, $\mathcal{L}_F$ is the late functional-activity penalty, and Dose is total administered dose in normalized units. Dashes indicate values not reported for the corresponding comparisons.

| Comparison | Setting | $c(T)$ | CTB | $\mathcal{L}_F$ | Dose |
| --- | --- | ---: | ---: | ---: | ---: |
| Objective | Full objective | 0.473 | 0.772 | 0.065 | 2.569 |
| Objective | No final-tumor term | 1.766 | 1.513 | 0.071 | 0.000 |
| Objective | No functional term | 0.510 | 0.802 | 0.092 | 2.300 |
| Observation | Full input | 0.485 (0.012) | 0.790 (0.015) | – | 2.428 (0.122) |
| Observation | Reduced input | 0.467 (0.024) | 0.777 (0.021) | – | 2.655 (0.301) |
| Observation | Schedule-only input | 0.442 (0.000) | 0.753 (0.000) | – | 3.000 (0.000) |
| History | $H = 3$ | 0.491 (0.015) | 0.797 (0.010) | – | 2.368 (0.060) |
| History | $H = 4$ | 0.503 (0.019) | 0.806 (0.012) | – | 2.312 (0.071) |
| History | $H = 5$ | 0.485 (0.012) | 0.790 (0.015) | – | 2.428 (0.122) |

The near-zero dose obtained without the final-tumor term is rounded to 0.000; its mean is approximately $1.61 \times 10^{-5}$. The complete objective ablations are reported below.

#### Table S4 | Complete objective ablations (continued)

Mean outcomes across 32 test virtual patients from one training run. Four objective terms were removed individually, with the remaining settings unchanged. Main Fig. 5b shows these outcomes relative to the corresponding full-objective values.

| Setting | $c(T)$ | CTB | $\mathcal{L}_F$ | Dose |
|---|---:|---:|---:|---:|
| Full objective | 0.473 | 0.772 | 0.0654 | 2.569 |
| No final-tumor term ($w_T = 0$) | 1.766 | 1.513 | 0.0707 | $1.61 \times 10^{-5}$ |
| No CTB term ($w_A = 0$) | 0.722 | 1.018 | 0.0254 | 1.542 |
| No functional term ($w_F = 0$) | 0.510 | 0.802 | 0.0916 | 2.300 |
| No efficiency term ($w_E = 0$) | 0.475 | 0.773 | 0.0673 | 2.562 |

#### Table S5. Comparison of ten treatment strategies

Mean outcomes across 32 test virtual patients after averaging three runs within each patient. All strategies were evaluated using the same objective and dose constraints. Here $c(T)$ denotes final relative tumor burden, CTB denotes cumulative tumor burden, and Dose is the total administered dose in normalized units. Lower objective values indicate better performance.

| Strategy | Objective | $c(T)$ | CTB | Dose |
|---|---:|---:|---:|---:|
| Diagonal CMA-ES | 2.064 | 0.493 | 0.827 | 2.036 |
| DiFCoN | 2.167 | 0.486 | 0.790 | 2.427 |
| Patient-specific gradient optimization | 2.226 | 0.588 | 0.957 | 1.884 |
| Validation-derived open loop | 2.283 | 0.590 | 0.815 | 2.357 |
| SAC | 2.292 | 0.474 | 0.748 | 3.000 |
| MPC | 2.426 | 0.660 | 1.032 | 2.035 |
| Combination | 2.571 | 0.623 | 0.879 | 3.000 |
| Anti-4-1BB | 2.757 | 1.106 | 1.145 | 1.000 |
| No treatment | 3.405 | 1.766 | 1.513 | 0.000 |
| Anti-PD-1 | 3.461 | 1.405 | 1.314 | 2.000 |

These results were obtained from a separate benchmark evaluation and may differ slightly from the reference strategy results in Supplementary Table S4.

#### Table S6. Fitted reaction-model parameters

Parameter estimates obtained by joint calibration of the neural drift and mechanistic model using data from all four treatment groups. These parameters were used for subsequent model analyses and virtual-patient simulations.

| Parameter | Meaning | Fitted value |
|---|---|---:|
| $r_C$ | Tumor growth rate ($\text{day}^{-1}$) | 0.267547 |
| $K$ | Tumor carrying capacity ($\text{mm}^3$) | 5999.998 |
| $\eta$ | $CD8^+$ T cell-mediated tumor killing coefficient ($\text{day}^{-1}$) | 0.106462 |
| $\sigma$ | $CD8^+$ T cell influx rate ($\text{day}^{-1}$) | 0.0784780 |
| $\lambda$ | Antigen-dependent $CD8^+$ T cell proliferation rate ($\text{day}^{-1}$) | 0.178776 |
| $K_S$ | Half-saturation tumor volume for antigen-dependent $CD8^+$ T cell proliferation ($\text{mm}^3$) | 252.561 |
| $f_B$ | Anti-4-1BB effect on $CD8^+$ T cell influx | 2.27072 |
| $g_B$ | Anti-4-1BB effect on $CD8^+$ T cell proliferation | 2.47246 |
| $g_P$ | Anti-PD-1 effect on $CD8^+$ T cell proliferation | 1.38693 |

Effective $CD8^+$ T cell abundance $N$ is normalized to its calibration baseline with $N(t_0) = 1$. The rates $\eta$ and $\sigma$ are fitted on this scale in $\text{day}^{-1}$. The drug-effect coefficients $f_B$, $g_B$ and $g_P$ are dimensionless. Fixed reaction parameters and activity coefficients are specified in Supplementary Methods. The fitted value of $K$ was close to the upper calibration bound of 6000 $\text{mm}^3$.
